# Programmable control of BMP signaling with *de novo* receptor-specific modules

**DOI:** 10.64898/2026.11.27.764410

**Authors:** David S. Lee, Xinru Wang, Jordi Guillem-Marti, Cynthia S. Hinck, Tristin Alexander Schwartze, Stefanie A. Morosky, Yong Hwan Kim, Wei Yang, Maria-Pau Ginebra, S. Paul Oh, Beth L. Roman, Andrew P. Hinck, David Baker

## Abstract

Bone morphogenetic protein (BMP) signaling controls the patterning of embryos, as well as the development, regeneration and homeostasis of the cardiovascular and musculoskeletal systems. Roughly 15 BMPs, and closely related growth and differentiation factors (GDFs), act promiscuously through only three type II and four type I BMP receptors. We explored a modular computational protein design based approach to selectively activate BMP receptor signaling in a cell-type selective manner. We designed high-affinity, receptor-specific, and monomeric binding proteins that function as antagonists when unlinked, but as selective tetravalent agonists that selectively recruit defined receptor complexes when tethered. As a proof of concept for cell-type-selective signaling, we focused on endothelial cells, which preferentially express the type I receptor ACVRL1 alongside multiple type II receptors. We engineered selective ACVRL1-type II agonists and systematically optimized receptor combinations and orientations to activate signaling activity in vitro. The optimized agonists induced ACVRL1-dependent BMP signaling selectively in endothelial cells, demonstrating that differential receptor expression, coupled with high de novo binding protein selectivity, can be exploited to achieve cell-type-selective signaling. In vivo, an optimized Fc-fused ACVRL1-ACVR2A agonist reduced the number of arteriovenous malformations in a hereditary hemorrhagic telangiectasia 1 (HHT1/*ENG*) mouse model. Together, these results establish a versatile platform for elucidating BMP receptor signaling mechanisms and developing cell-type-selective therapeutics.

## INTRODUCTION

Achieving precise control over cell signaling is particularly challenging when multiple promiscuous ligands share overlapping sets of receptors. Bone morphogenetic proteins (BMPs) and growth and differentiation factors (GDFs) are an essential family of ∼15 ligands in humans that influence diverse vital processes through seven BMP receptors: four type I receptors (ACVRL1, ACVR1, BMPR1A, and BMPR1B) and three type II receptors (BMPR2, ACVR2A, and ACVR2B). BMPs are expressed as disulfide-linked dimers and recruit two type I and two type II receptors to generate a signaling competent heterotetrameric receptor complex (Fig. 1a). The high structural and sequence similarity among BMP receptor extracellular domains (ECDs) (Supplementary Fig. 1) contributes to the promiscuity of native ligands^1^, which can engage multiple receptor combinations to form varied signaling complexes. Together with differences in receptor expression across cell types, this promiscuity contributes to the diverse biological responses elicited by native BMP ligands^2–4^.

**Figure 1.**
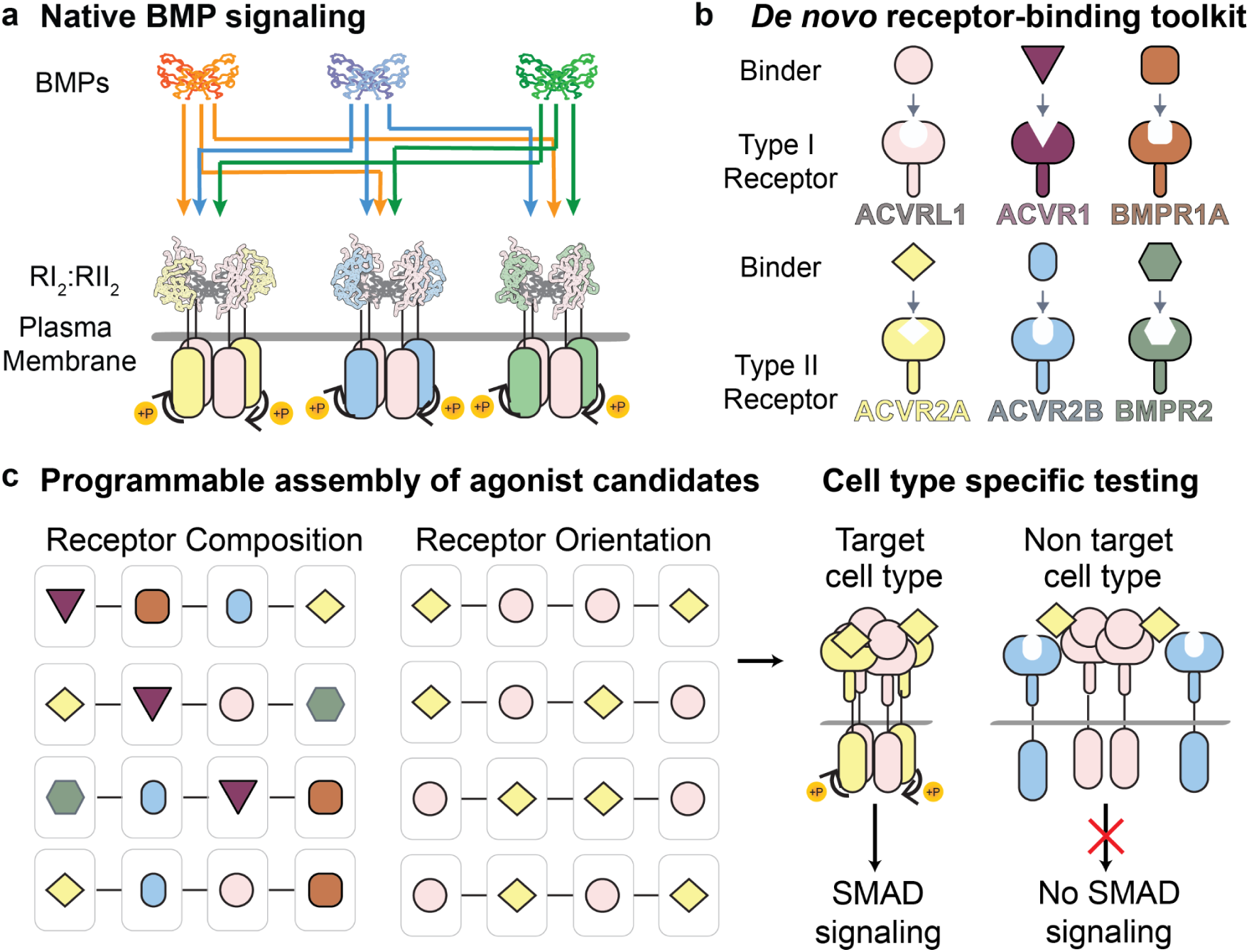
A de novo receptor-binding toolkit for programmable, cell-type-specific control of BMP signaling. (a) Native BMP signaling architecture and the promiscuity problem. A dimeric BMP ligand recruits a heterotetrameric complex of two type I receptors (ACVRL1, ACVR1, BMPR1A, BMPR1B) and two type II receptors (BMPR2, ACVR2A, ACVR2B). As 15 BMPs share 7 highly similar receptors, native assembly is promiscuous. (b) The *de novo* binding protein toolkit: one receptor-specific binding protein designed per BMP receptor (ACVRL1, ACVR1, BMPR1A, BMPR2, ACVR2A, ACVR2B). (c) Combinatorial assembly of tetrameric binding protein agonists. Bespoke agonists can be generated by selecting a pair of receptors to target, designing and optimizing agonists which target those receptors, then agonists can be used to activate cell types with corresponding receptors, whereas others do not.

The physiological context-dependent regulation makes it difficult to treat diseases related to aberrant BMP signaling with native ligands^5,6^, as administration of native BMP ligands can activate various receptor complexes and cause undesired pleiotropic effects. To date, native BMP ligands have only been approved for bone regeneration, as active rhBMP-2 can be constrained to the site of the bone injury on a scaffold^7^. Additionally, BMPs are poorly soluble at physiological pH (^8^), have short half-lives in circulation (∼6.7 minutes)^9,10^, and are difficult to produce recombinantly due to a complex disulfide-bonding network^1^, further limiting their therapeutic potential. Developing effective treatments for diseases associated with downregulated BMP signaling, such as hereditary hemorrhagic telangiectasia (HHT) and pulmonary arterial hypertension (PAH), thus remains challenging. Engineered agonists that recruit BMP receptors with clustering bispecific antibodies support clustering agonism as a therapeutic strategy^11^. However, developing modular approaches to selectively activate or inhibit BMP signaling through defined receptor complexes remains a major challenge, limiting our ability to dissect signaling mechanisms and engineer targeted therapeutics.

We reasoned that *de novo* protein design could address the limitations of native BMP ligands by providing precise control over receptor engagement and assembly. We therefore set out to develop a modular toolkit of receptor-specific binding proteins (Fig. 1b) that could be combined in defined compositions and orientations (Fig. 1c, left) to systematically investigate how receptor composition and orientation influence BMP signaling, as measured by phosphorylation of SMAD1/5/9 (pSMAD1/5/9) and induction of gene expression (Fig. 1c, right). As BMP receptor expression varies across cell types, we hypothesized that agonists recruiting a particular combination of receptors could selectively activate cells that express that receptor profile.

## RESULTS

### Design and screening of high affinity *de novo* BMP receptor binding proteins

To generate *de novo* binding proteins that target specific receptor-specific surface residues, we utilized experimentally determined structures of BMP receptor ECD:BMP complexes, which were available for all of receptor ECDs studied except ACVR1, from the Protein Data Bank as design targets. We particularly focused on solvent-accessible, hydrophobic residues in the ligand-binding pocket that are unique to each target for high affinity and specificity. Binding proteins to ACVR1 and BMPR1A were generated via strand-pairing diffusion in a previous publication^12^. RIFgen, RIFdock^13^, site-saturation mutagenesis (SSM), and protein-MPNN^14^ were used to generate thousands of candidate binding protein sequences against ACVRL1 (PDB: 6SF2), BMPR2 (PDB: 2HLQ), ACVR2A (PDB:5NH3), and ACVR2B (PDB: 5NGV)) (see Methods). These binding protein designs were filtered by computational metrics (see Methods) to select candidates for experimental screening.

We initially screened candidate binding proteins using yeast surface display and FACS with fluorescently labeled target receptor ECD to identify candidate receptor-binding proteins (Methods). The most enriched designs were expressed and purified from *E. coli* and tested for binding by bio-layer interferometry (BLI). Validated binding proteins were optimized with SSM and/or protein-MPNN to increase affinity until they had a K_D_ of less than 100 nM and further screened for monodispersity via size exclusion chromatography (SEC). The optimized designs (Fig. 2a-f, left) have a three- or four-helical topology, make contacts with key hydrophobic residues in the target receptors, and have high affinity to their target receptor ECDs. ACVRL1, ACVR2A, and ACVR2B binding proteins have K_D_s at or below 10 nM (Fig. 2a-d, right; sequence in Supplementary Fig.2g), whereas K_D_s for BMPR2 binding proteins were slightly weaker, at 40 nM and 98 nM (Fig. 2e-f, right). In addition to high affinity, binding proteins were also monodisperse and soluble as determined with SEC (Supplementary Fig. 2a-f).

**Figure 2.**
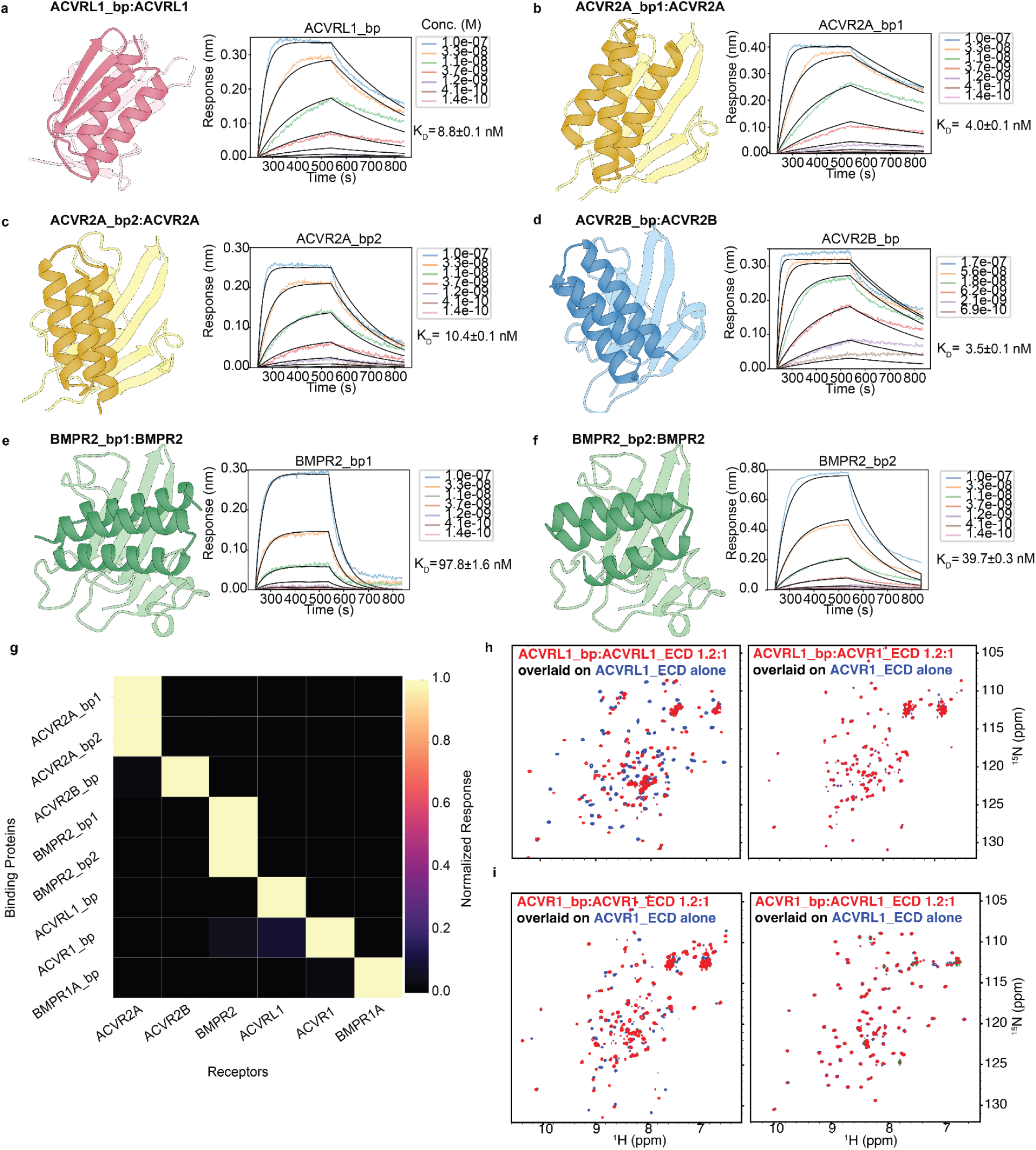
Design and biophysical characterization of a *de novo* toolkit of high-affinity BMP-receptor binding proteins. (a-f) (left) binding protein:extracellular domain (ECD) complex model of each binding protein characterized. (right) Bio-layer interferometry (BLI) sensorgram for each binding protein with its cognate receptor ECD with binding protein concentration in molar. (g) Cross-reactivity specificity of each optimized binding protein (rows) against all type I and type II BMP receptors (columns). (h) NMR data of ACVRL1_bp binding ACVRL1-ECD (left) or ACVR1-ECD (right). (i) NMR data of ACVR1 binding protein binding ACVR1-ECD (left) or ACVRL1-ECD (right).

### Designed BMP receptor binding proteins are highly specific for their cognate receptor ECDs

To evaluate receptor specificity, we systematically measured cross-reactivity of each optimized binding protein against all type I and type II BMP receptor ECDs using BLI (Fig. 2g). Each binding protein showed strong binding to its cognate target with minimal to no detectable interaction with other receptors, even within type I/II families. The high degree of selectivity reflects our use of local backbone sampling and side-chain redesign around receptor-specific contact residues, which concentrate interface complementarity within divergent sequence regions on the target receptors rather than conserved backbone motifs (Supplementary Fig. 3). To further evaluate receptor specificity using an orthogonal approach, we used nuclear magnetic resonance (NMR) spectroscopy to assay the specificity of ACVRL1_bp and ACVR1_bp against ACVRL1-ECD and ACVR1-ECD. The ACVRL1-specific binding protein specifically interacted with ACVRL1-ECD (Fig. 2h, left), with no detectable chemical shift perturbations observed for ACVR1-ECD (Fig. 2h, right), even at a receptor ECD concentration of 100 µM and a binding protein-to-receptor molar ratio of 1.2:1. ACVR1_bp had similar results against ACVRL1- and ACVR1-ECDs (Fig. 2i). Together, these results confirm the high receptor specificity of the designed binding proteins, forming a panel of specific building blocks for BMP receptor binding.

### Crystal structures validate designed BMP receptor-binding interfaces

To determine whether the binding proteins engage their target receptors as designed, we determined co-crystal structures of two ACVR2A binding proteins in complex with ACVR2A ECD, at resolutions of 2.25 Å (ACVR2A_bp1) and 1.75 Å (ACVR2A_bp2) (Fig. 3a,b). Each binding protein adopted the designed fold and bound the receptor as in the designed model. The C_α_ r.m.s.d. between design model and crystal structure was 0.68 Å for ACVR2A_bp1 and 1.39 Å for ACVR2A_bp2 over the designed binding protein alone, and 1.30 and 1.28 Å, over the full design-receptor complexes, respectively. Both structures closely recapitulated the designed hydrophobic interfaces mediated by the targeted residues (Fig. 3c-f).

**Figure 3.**
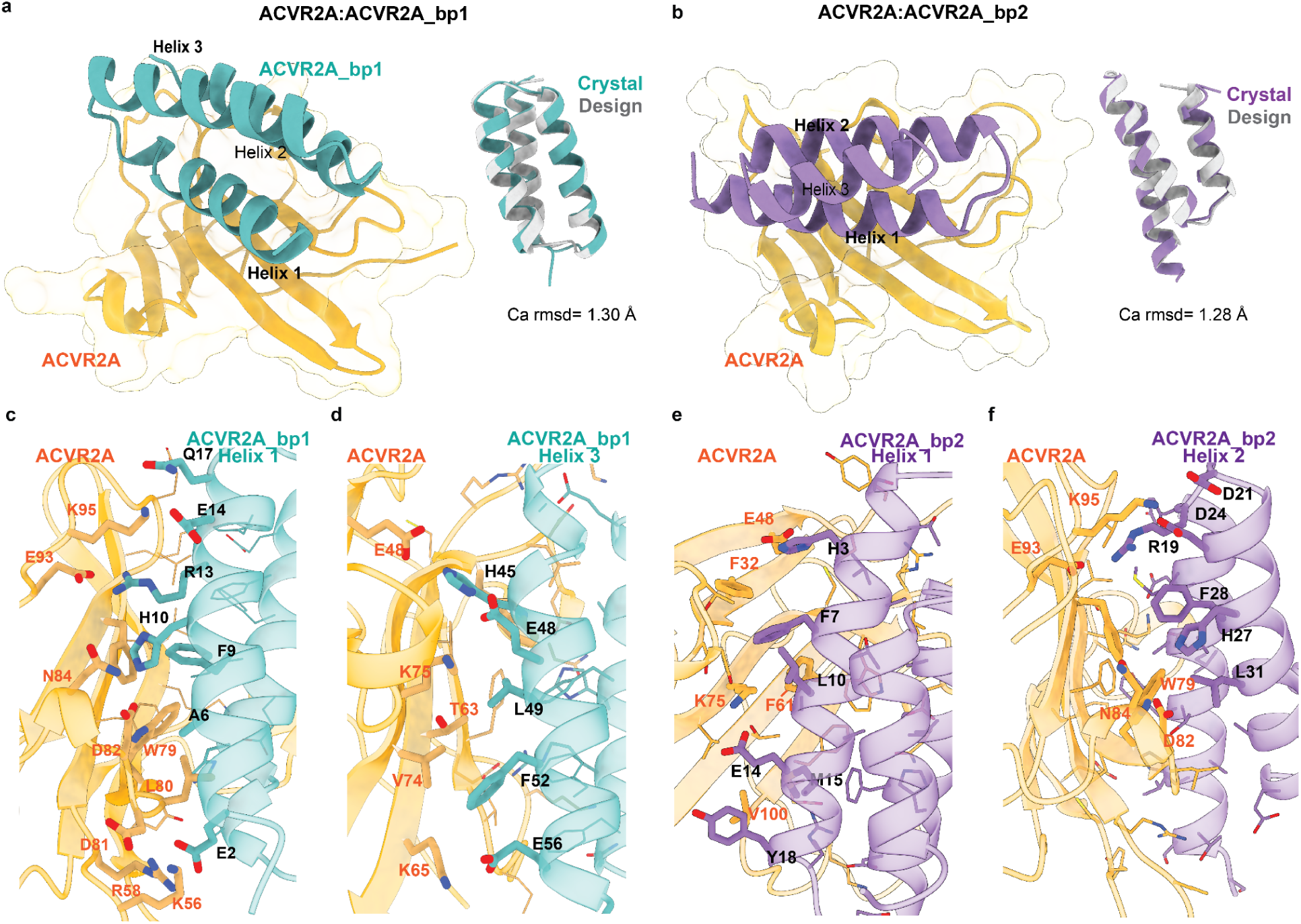
Crystal structures of two designed ACVR2A binding proteins. (a-b) Two designed ACVR2A binding protein–receptor complexes were solved by X-ray crystallography and compared to the predicted model: ACVR2A_bp1 (2.25 Å) and ACVR2A_bp2 (1.75 Å). Binding proteins overlaid alone had a Cα rmsd of 0.68 Å and 1.39 Å respectively. (c) ACVR2A_bp1’s key interactions in helix 1:ACVR2A_ECD. (d) ACVR2A_bp1’s key interactions of helix 3: ACVR2A_ECD. (e) ACVR2A_bp2’s key interactions in helix 1:ACVR2A_ECD. (f) ACVR2A_bp2’s key interactions of helix 2: ACVR2A_ECD.

To compare the designed binding modes with native ligand–receptor interactions, we superimposed the experimental structures onto the BMP-2–ACVR2A–BMPR1A complex (PDB: 2GOO). Both designed binding proteins occupied the native BMP-2-binding surface of ACVR2A (Supplementary Fig. 4), suggesting that the binding proteins would compete with native ligands for receptor engagement. Together, these structures validate the designed binding modes at atomic resolution and provide a structural basis for both receptor-specific recognition and antagonism through occlusion of the native ligand-binding interfaces.

### Cell-type receptor expression nominated ACVRL1-type II receptor in endothelial cells for selective targeting

Generating cell-type selective agonists with receptor-specific binding modules requires identifying receptor combinations that are preferentially co-expressed on a targeted cell population. As ACVRL1 expression is predominantly restricted to endothelial cells^15–17^, we reasoned that combining an ACVRL1 binding module with a type II BMP receptor binding module would direct agonist activity selectively to the vascular endothelium. To test whether ACVRL1-type II co-expression could confer cell-type selectivity, we quantified joint receptor expression for each *ACVRL1* and type II BMP receptor pair by taking the product of two receptors from pseudobulk transcriptomic profiles of cell types from a single-cell atlas^18^. Endothelial cell types had significantly higher co-expression of *ACVRL1* and any type II receptor when compared to all other cell types with pseudobulk profiles (126 cell types) (Mann-Whitney P ≤ 7.7×10^-6^ for each pairing, r ≥ 0.95) and each compartment (as labeled in ^18^) individually (Dunn’s adjusted P ≤ 0.05) (Fig. 4a). Stromal cells were the next highest co-expressing cell compartment, ranging from 4.1-18 fold lower co-expression of *ACVRL1* and type II receptors than endothelial cells. We therefore utilized EA.hy926, an endothelial cell line (fusion of HUVEC and A549) that natively expresses *ACVRL1* and type II receptors^19^, transduced with a BMP-responsive mCherry reporter (EA-BRE). To verify that the endogenous ACVRL1 signaling was functional in these cells, we treated EA-BRE cells with BMP9, one of the two primary physiological ligands for ACVRL1, and observed a dose-dependent response (Fig. 4b).

**Figure 4.**
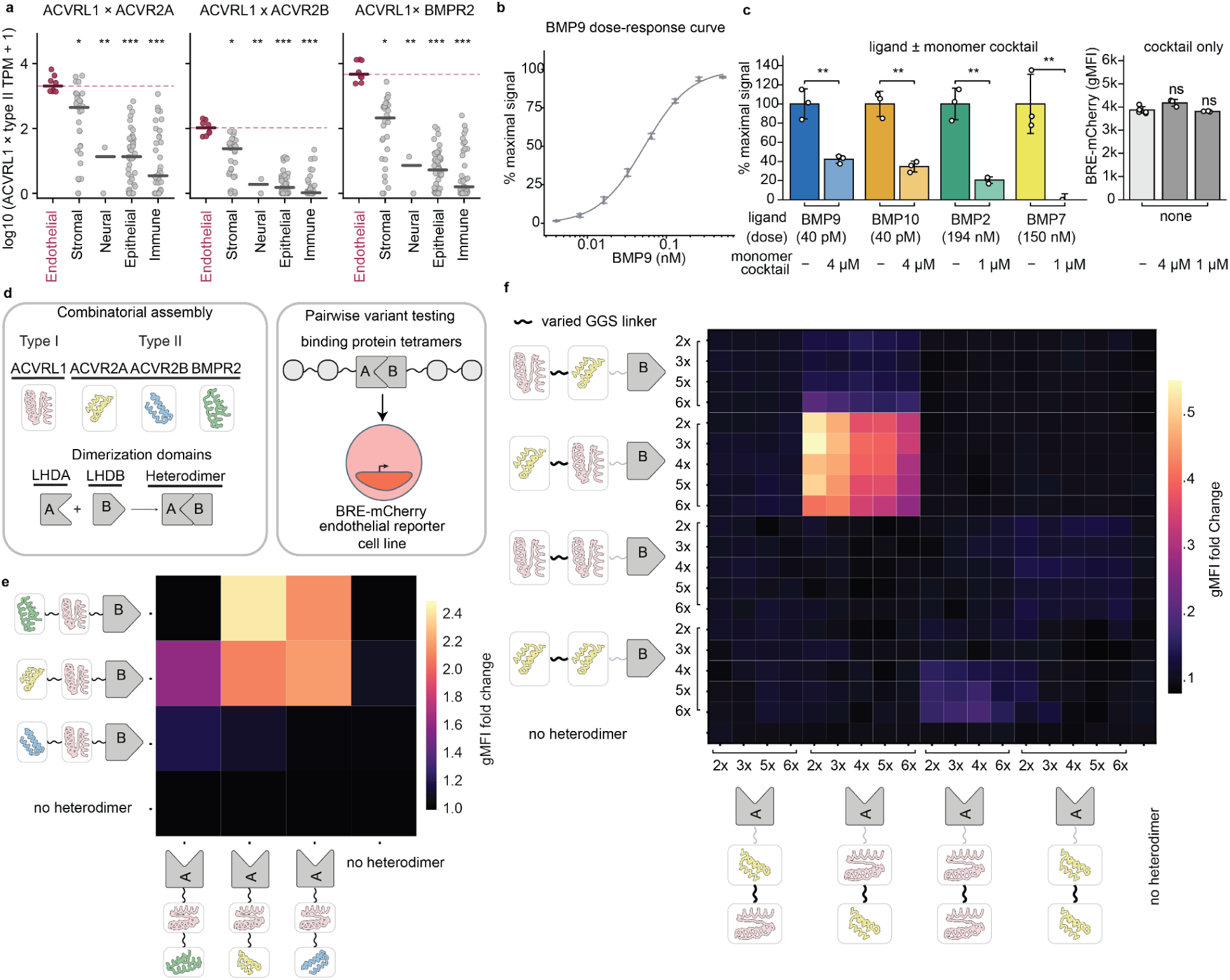
Programmable agonist assembly. (a)**(a)** Paired expression of ACVRL1 and type II BMP receptors across 126 human cell types grouped into five cellular compartments. Each point represents a cell-type pseudobulk profile, calculated as log₁₀(ACVRL1 CPM × type II receptor CPM + 1). Endothelial cells exhibited the highest paired expression across all three receptor combinations (two-sided Mann–Whitney U test, P = 7.7 × 10⁻⁶, 4.0 × 10⁻⁶, and 2.6 × 10⁻⁶; rank-biserial r = 0.95, 0.98, and 1.00 for ACVR2A, ACVR2B, and BMPR2, respectively). Pairwise comparisons between endothelium and other compartments were performed using Dunn’s test with Benjamini–Hochberg correction (*P < 0.05, **P < 0.01, ***P < 0.001). (b) Dose response curve of BMP9 on reporter cell line (EA-BRE). (c) Pre-incubation of binding protein cocktail (4 µM for BMP9/10, 1 µM for BMP2/7) or PBS on reporter cells prior to addition of BMP2/7/9/10 on EA-BRE cells. (d) Binding proteins can be linked with heterodimerization domains (LHD) to create mix-and-match variants of tandemly linked binding proteins (left) to recruit a tetrameric receptor complex (right). (e) A heatmap of EA-BRE reporter signal generated by pairwise combinations of LHD fusions at a fixed linker length. (f) Linker length between binding proteins and binding protein orientation screen for an ACVRL1 x ACVR2A agonist.

### Monomeric BMP receptor binding proteins engage native cell-surface BMP receptors and antagonize signaling in endothelial reporter cells

We sought to verify that the designed monomeric binding proteins engage their cognate receptors directly on the cell surface. Because the BMP receptor binding proteins were designed to occupy the ligand binding pocket of the receptors without inducing receptor oligomerization, successful cell-surface engagement should antagonize native BMP signaling in EA-BRE. A BMP dimer simultaneously engages up to four receptors and promiscuity and thus binds with avidity and with multiple available targets on cells, whereas each monomeric binding protein engages only a single receptor. Monomers must therefore be present at high concentrations and in combination to compete against native ligands, especially highly potent BMPs, such as BMP9 and BMP10. We therefore pre-incubated EA-BRE with a cocktail of all receptor-specific binding proteins (4 μM each for BMP9- and BMP10-treated cells, 1 μM each for BMP2- and BMP7-treated cells) prior to stimulation by the EC_50_ of each BMP to increase the likelihood that every receptor a ligand could use would be occupied. This led to significantly reduced reporter activity induced by all four BMPs (Fig. 4c; Two-sided Student’s t-test: BMP9 p-value = 0.0035, BMP10 p-value = 0.0014, BMP2 p-value = 0.0012, BMP7 p-value = 0.0032), consistent with the hypothesis that receptor occupancy blocks productive complex assembly. EA-BRE treated only with the cocktail of binding proteins showed no significant shift compared to unstimulated cells. These data suggest that the binding proteins can engage and occupy cell-surface BMP receptors.

### Modular assembly of BMP receptor binding proteins generates programmable agonists

Having established that binding modules antagonize BMP signaling and remain inactive on their own, we sought to assemble productive complexes with tethered binding proteins. We first sought to mimic native BMPs, where each monomeric binding protein can engage one type I and one type II receptor, and homodimers or heterodimers of these can be dimerized to assemble heterotetrameric receptor complexes. To do so, we tethered two binding proteins to heterodimerization scaffolds (LHD101A and LHD101B^20^) with flexible linkers that upon dimerization can recruit a heterotetrameric receptor complex that induces pSMAD1/5/9 and downstream gene expression and measured activity in EA-BRE (Fig. 4d).

We initially fused each heterodimerization domain to an ACVRL1 binding protein and a type II binding protein via 6×GGS linkers to provide sufficient conformational freedom for receptor engagement without steric hindrance, and tested every heterodimer pair alongside single fusions as controls for reporter activity (Fig. 4e). A single unit of two binding proteins and a heterodimerization domain did not induce signaling, supporting the concept that a heterotetrameric receptor complex is essential for robust BMP signaling^21–23^. In the pairwise combinations, we found that all ACVRL1-type II receptor binding proteins were able to stimulate EA-BRE, though not in all configurations. This suggests that an active BMP signaling receptor complex requires a particular orientation for phosphorylation of SMADs, similar to cytokine signaling for phosphorylation of JAK/STATs^24,25^.

To further explore the dependence of agonism on the orientation and distance between binding proteins, we focused on a pair of receptors, ACVRL1 and ACVR2A. We tested all potential configurations of the two binding proteins tethered to the heterodimerization domain, and varied linker lengths from 2–6x GGS (Fig. 4f) to tighten inter-receptor spacing and restrict conformational degrees of freedom. Among these arrangements, only configurations with two type I and type II receptors, matching the native complex recruited by BMPs, produced detectable reporter activity. For the highest-signaling arrangement (LHD101A/B-ACVRL1-ACVR2A), shorter linkers between the binding subunits gave higher signaling amplitude. These data suggest that recruited receptor complexes must be positioned in a particular manner to allow the intracellular kinase domains to trans-phosphorylate.

### Single molecule agonists enable cell-type selective signaling

To prevent competitive inhibition from non-assembled heterodimeric units, we set out to generate single-chain tetramers containing two ACVRL1 and two ACVR2A binding proteins to match the most active LHD101A/B-paired heterodimers. We similarly varied binding protein order and linker lengths in the tetramers and found that a longer central linker but shorter terminal linkers improved potency, and the ACVR2A-ACVRL1-ACVRL1-ACVR2A configuration elicited the highest signal amplitude (Fig. 5a–c). Although the designed agonists approach the potency of BMP9, they exhibited a lower maximal signaling amplitude. This may be because BMP9 recruits a further diverse set of BMP receptors, increasing the total number of kinase domains available to phosphorylate SMADs. In addition, BMP9 has higher affinity to its target receptors^26^ than the designed binding proteins to their target receptors, potentially providing longer residence times of active complexes. Geometry and optimal linkage between binding protein subunits may further explain differences in amplitude of signaling. We chose an optimized variant, ACVR2A-G-ACVRL1-4xGGS-ACVRL1-G-ACVR2A, hereafter referred to as linear ACVRL1-ACVR2A, based on potency and amplitude of signal (Fig. 5c) for further characterization in endothelial cells.

**Figure 5.**
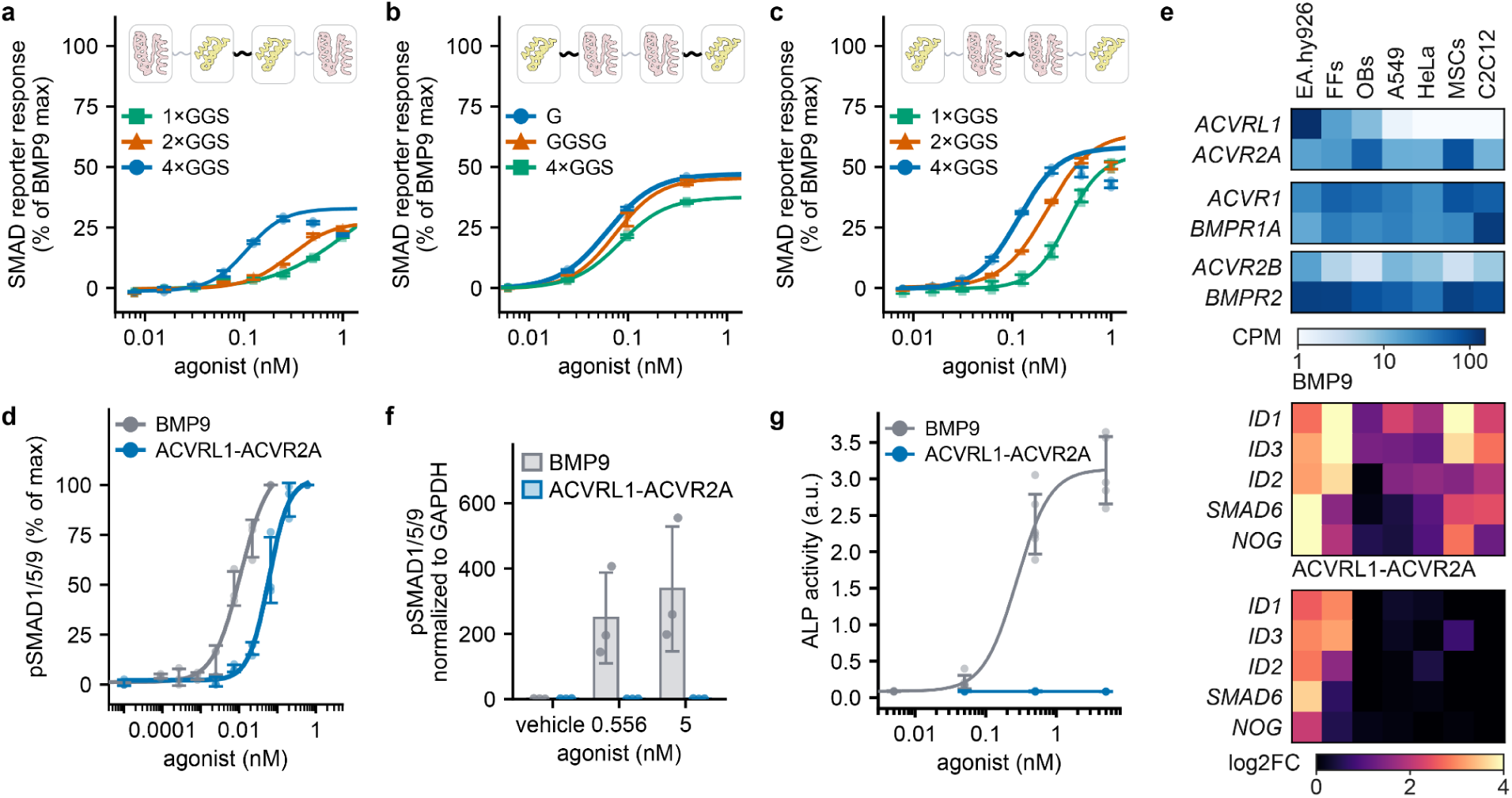
Endothelial cell targeting with ACVRL1-gated agonists. (a-c) Optimization of single-chain agonists via linker length variation. Dose–response curves showing SMAD reporter activation by agonists comprising two ACVRL1_bp (pink) and two ACVR2A_bp1 (yellow) binding proteins connected by flexible GS linkers. Thick black lines indicate the linkers varied in each panel (a–c). Responses are normalized to the maximum BMP9 response. (d) HUVEC stimulation by linear ACVRL1-ACVR2A agonist and BMP9 for 45 minutes and assayed by Western Blot for pSMAD1/5/9. (e) (top) RNA-seq expression of BMP receptors from seven different cell types. Target receptors, ACVRL1 and ACVR2A are at the top, type I receptors in the middle, type II receptors below. (middle) Effects of BMP9 on BMP-downstream signaling genes in seven cell types from RNA-seq after 4 hour stimulation. (bottom) Effects of linear ACVRL1-ACVR2A agonist on BMP-downstream signaling genes in seven cell types from RNA-seq after 4 hour stimulation. (f) C2C12 stimulation by linear ACVRL1-ACVR2A agonist and BMP9 for 45 minutes and assayed by Western Blot for pSMAD1/5/9. (g) ALP activity of linear ACVRL1-ACVR2A agonist and BMP9 on C2C12 cells.

We first compared induced phosphorylation of SMADs by linear ACVRL1-ACVR2A or BMP9 in human umbilical vein endothelial cells (HUVECs; Fig. 5d, Supplementary Fig. 5). Linear ACVRL1-ACVR2A phosphorylated SMAD1/5/9 at a similar potency to BMP9 (linear ACVRL1-ACVR2A EC_50_: 59 pM; BMP9 EC_50_: 11 pM), demonstrating that the optimized agonist robustly triggers phosphorylation in primary human endothelial cells.

To capture the effect of the designed agonist against a broader portfolio of cell types, we used RNA-seq to profile the effects of linear ACVRL1-ACVR2A and BMP9 in seven cell types (EA.hy926, hFFs, hOBs, A549, HeLa, hMSCs, C2C12) that differentially express BMP receptors (Fig. 5e, top). All cell types expressed *ACVR2A*, while only EA.hy926, an endothelial cell line, and hFFs, a stromal cell type, expressed *ACVRL1* at >10 CPM.

Every cell type was responsive to BMP9 and induced known BMP-responsive genes (*ID1, ID2, ID3, SMAD6, and NOG*) (Fig. 5e, middle). By contrast, linear ACVRL1-ACVR2A induced transcription of these genes in only two of the cell lines that expressed *ACVRL1* (Fig. 5e, bottom). In EA.hy926 cells, linear ACVRL1-ACVR2A and BMP9 similarly induced *ID1*, *ID2*, and *ID3* (ACVRL1-ACVR2A log2FC: 2.6, 2.6, 3.0; BMP9 log2FC: 2.7, 2.9, 3.2). In hFF cells, the linear ACVRL1-ACVR2A agonist induced *ID1*, *ID2*, and *ID3*, to a lesser extent than BMP9 (ACVRL1-ACVR2A log2FC: 3.0, 1.6, 3.2; BMP9 log2FC: 4.7, 3.7, 4.8), potentially due to the lower expression levels of *ACVRL1* in hFFs compared to EA.hy926 (hFF *ACVRL1* CPM: 16.1, EA.hy926 *ACVRL1* CPM: 160.6). In comparison, all cell types with <10 CPM of *ACVRL1* showed no induction of these genes with linear ACVRL1-ACVR2A, while BMP9 induced them in all tested cell types. These results suggest linear ACVRL1-ACVR2A selectively activates cells with the targeted receptor composition, circumventing the promiscuity of endogenous BMPs.

### Functional selective agonism with an ACVRL1-ACVR2A agonist in mouse myoblasts

Given the promiscuous nature of BMPs and pleiotropic effects across many cell types, we sought to demonstrate a functional difference between BMP9 and linear ACVRL1-ACVR2A. While BMP9 potently activates ALK1 on endothelial cells to induce canonical BMP targets, it can also induce other pathways, such as an osteogenic program in C2C12 mouse myoblasts^27^. RNA-seq analysis showed that C2C12 cells express type I BMP receptors *Acvr1* and *Bmpr1a* and all type II BMP receptors, but do not express *Acvrl1* (Fig. 5e, Supplementary Fig. 6). In these cells, BMP9 treatment induced pSMAD1/5/9, canonical BMP target genes, and markers of early osteogenic signaling, whereas linear ACVRL1-ACVR2A did not (Fig. 5f; Supplementary Fig. 6). Compared to unstimulated controls, BMP9 treatment returned 199 differentially expressed genes, whereas linear ACVRL1-ACVR2A returned only four (Supplementary Fig. 6c). Finally, to investigate functional differentiation of C2C12 cells toward an osteoblast-like phenotype, we utilized an alkaline phosphatase (ALP) assay^28^. In this assay, BMP9 strongly induced ALP activity, while the linear ACVRL1-ACVR2A agonist did not (Fig. 5g). Together, these data suggest that receptor level specificity encoded with the designed agonist provides cell type selectivity through targeted activation of BMP signaling.

### Designed BMP agonists prevent vascular defects in an HHT mouse model

Hereditary hemorrhagic telangiectasia (HHT) is an autosomal dominant vascular disorder caused by loss-of-function mutations in *ACVRL1* or endoglin (*ENG*), which encodes the accessory receptor that captures BMP9/10 and presents them to the ACVRL1-type II receptor complex. The resulting insufficient BMP signaling drives development of arteriovenous malformations (AVMs) and telangiectasias^29,30^. As *ACVRL1* remains intact in *ENG*-deficient disease (HHT-1), we asked whether an ACVRL1-ACVR2A ligand could compensate for the loss of *ENG* and reduce AVM formation in vivo.

Mice and humans share almost entirely orthologous BMP receptor sequences, so our designed ligand required no sequence modifications. However, the small size of these ligands leaves them prone to rapid renal clearance and limits their systemic therapeutic potential. To extend circulating half-life of the agonist, we generated a mouse Fc-fused ACVRL1-ACVR2A agonist, hereafter mFc-ACVRL1-ACVR2A, and demonstrated that the Fc-scaffolded molecule retains signaling activity in EA-BRE reporter cells (Fig. 6a).

**Figure 6.**
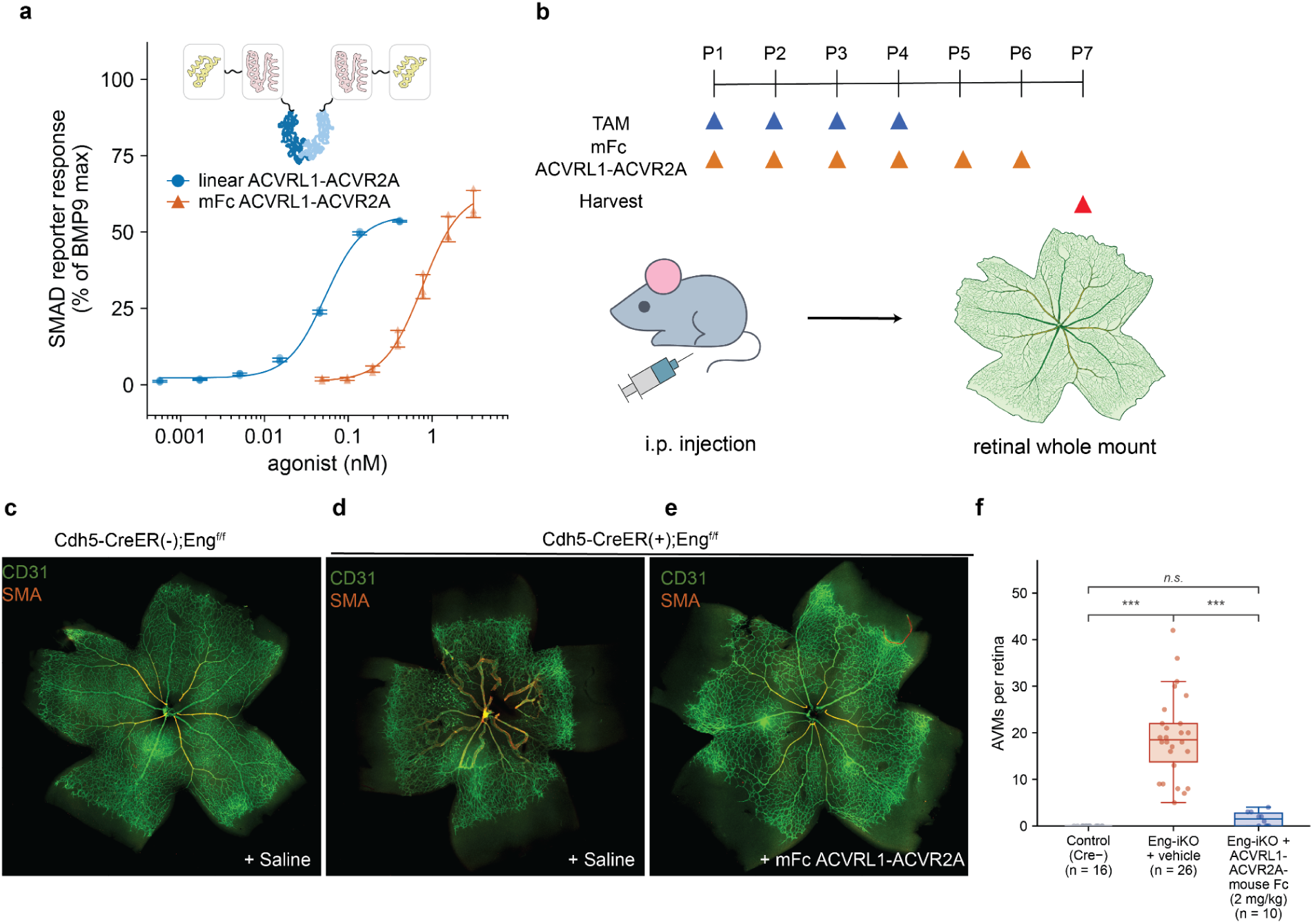
In-vivo efficacy of a designed ACVRL1-ACVR2A agonist in a mouse HHT model (Eng-iECKO). (a) Comparison of linear ACVRL1-ACVR2A and mouse Fc-scaffolded ACVRL1-ACVR2A. (b) Neonatal endothelial tamoxifen-inducible Eng-knockout (Eng-iECKO) retinal AVM model testing a mouse Fc agonist targeting ACVR2A and ACVRL1 and dosing timeline. Tamoxifen was given P1–P4, ligand injected i.p. P1–P6, then mice were harvested for retinal whole mount microscopy. (c-e) In-vivo rescue of an HHT retinal arteriovenous malformation phenotype by an Fc-fused designed BMP agonist. Retinas imaged via whole-mount microscopy and CD31 and SMA staining. Representative whole-mount widefield micrographs of retinal vasculature stained for CD31 (endothelium) and SMA (arterioles). (f) Number of arteriovenous malformations in mice induced by Eng deletion in control, induced, and induced with treatment.

We tested mFc-ACVRL1-ACVR2A in *Eng*-iECKO mice, in which tamoxifen treatment induces Cre-mediated deletion of *Eng* in endothelial cells (Fig. 6b). As constitutive *Eng* knockout is embryonically lethal^31–34^, we induced gene deletion postnatally (P1–4), which resulted in development of retinal AVMs by P7 (Fig. 6c, d; ^30,35^). Injecting mFc-ACVRL1-ACVR2A intraperitoneally (P1-6), significantly reduced AVM number from 19.1 to 1.5 per retina at P7 (P = 3.2×10^-4^; Fig. 6e, f). These data demonstrate that mFc-ACVRL1-ACVR2A is active in vivo and prevents retinal AVMs in the absence of Eng.

## DISCUSSION

Separating receptor selection from receptor assembly allows modular construction of antagonists and agonists from a small number of de novo designed binding domains. The modules act as selective antagonists as monomers and as programmable agonists when assembled, with activity dependent upon receptor composition and geometry. Despite the high structural and sequence similarity among BMP receptors, our binding proteins exhibit high specificity by recognizing receptor-specific surface features, with experimentally determined structures closely matching their computational models. The tetrameric ACVRL1-ACVR2A agonist demonstrates receptor dependent activity most clearly in EA-BRE cells, where it reached similar potency to BMP9. In ACVRL1-expressing cells it only induced BMP-responsive genes similar to BMP, but did not induce SMAD phosphorylation or ALP activity in C2C12 cells as did BMP9. Selectivity is therefore programmed through the agonist, rather than imposed by delivery constraints, and the binding protein specificity, order, and linker lengths act as tunable knobs for controlling the potency and amplitude of BMP signaling.

Previous efforts to restrict BMP signaling used matrix-bound native ligands to localize the effects of the native ligand (i.e. BMP-2)^7^ or utilize bispecific antibodies that cluster ACVRL1 with BMPR2^11^. The modules developed here extend this principle, and the fusion geometry and affinity of the modules can be varied to tune potency and efficacy. Retargeting an agonist only requires swapping a binding module, though geometry optimization may be required depending on the geometric constraints of the target receptor signaling complex. Lastly, selectivity follows receptor expression, and not lineage, as any cell type expressing ACVRL1 and ACVR2A and relevant downstream machinery should respond to our designed agonist, leaving room for improvements in cell-specific targeting with masked binding proteins or alternatives.

Our results show that de novo receptor-binding modules can make BMP signaling programmable and cell-type selective, which suggests a route to agonists for diseases of insufficient signaling such as HHT and PAH, and provides reagents for dissecting which receptor complexes mediate each ligand’s effects. Prevention of AVMs by the Fc-fused agonists supports this direction, though leaves open reversal of established lesions, the effects of signaling in other ACVRL1-expressing cell types and tissues, and the drug-like properties (i.e. pharmacokinetics and immunogenicity) of designed agonists. Extending the platform beyond ACVRL1 and ACVR2A, our modular design approach could be used to generate and systematically screen libraries of agonists, and the resulting data could support models to predict signaling outcomes of designed agonists. Notably, though it has been proposed that asymmetric type II receptor recruitment could activate signaling^23^, we demonstrate with our toolkit the ability to generate receptor-complex-specific agonists. Our approach coupled with the growing transcriptomic atlases should enable construction of cell-type-specific agonists which drive productive association of receptor pairs co-expressed only on defined cell sub populations. Our approach should be extendable to the remainder of the TGF-β family and other cytokine and growth factor families, making receptor assembly a designable attribute that could enable precise control of a wide range of cell signaling pathways.

## Acknowledgments

This work is supported in part by grants from the Howard Hughes Medical Institute (D.B.), the Audacious Project (D.L. and X.W.), Breakthrough Fund Ligases Program (X.W.), Barrow Neurological Foundation (S.P.O), the Department of Defense, DOD W81XWH-17-1-0429 (A.H., B.R., and S.P.O.), the Ramón y Cajal grant (RYC2022-038006-I) from the Spanish State Research Agency and the European Union Next Generation, EU, Ministry of Science, Innovation and Universities and Recovery, Transformation and Resilience Plan MCIN/AEI/10.13039/501100011033, and the Maria de Maeztu Units of Excellence Programme CEX2023-001300-M (J. G.-M.), the Agencia de Gestió d’Ajuts Universitaris i de Recerca (AGAUR - 2025 SGR 00721), the Generalitat de Catalunya through the prize “ICREA Academia” (M.-P.G.).

## Author Contributions

D.L., X.W., J. G.-M., B.R., S.P.O, A.H., and D.B. designed the research. X.W., D.L., J. G.-M., W.Y. and A.H. designed and characterized the biochemical properties of designed binders. D.L. and S.A.M screened and characterized the designed binders in cultured cells and analyzed cellular assays. Y.H.K. and S.P.O. characterized the designed binders in mice and analyzed animal experiments. T.A.S, C.S.H. and A.H. prepared samples, collected data, and built the crystal models. D.L. and X.W. wrote the initial manuscript. All authors contributed to writing, editing and discussing the manuscript.

## METHODS

### Computational design of the BMP receptor binding proteins

Computational design against BMP receptors was done as in various previously described methods^12,13,36^. In brief, the PDBs of the extracellular domain of target receptors were downloaded from rcsb.org (ACVRL1:6sf2; BMPR1A: 1es7; ACVR2A:5nh3; ACVR2B:5ngv; BMPR2:2hlq) or AlphaFold predicted (ACVR1). For ACVRL1, ACVR2A, and BMPR2, we used Rosetta RIF dock followed by Rosetta Fast Design to design binding proteins to the extracellular domain of respective target receptors. The corresponding native ligand binding regions for each target were selected as the targeting interface. For each residue of the selected interface, Rotamer Interaction Field (RIF) was generated. Later, mini-protein scaffold sets, composed of 3 helical, 4 helical and ferredoxin scaffolds, were used to search for global shape complementarity with PatchDock. The docked scaffolds were then sequence-optimized using Rosetta FastDesign and evaluated by Rosetta Metrics including ddG, contact patch, and contact molecular surface. A total of 10,000 to 15,000 oligos encoding designs were generated for ACVRL1, ACVR2A, and BMPR2. For ACVR2B, helical motifs from ACVR2A binding protein 1 were extracted and grafted onto computationally pre-built 3 helical scaffold libraries^13^ obtaining a total of 5126 candidates.

### Yeast surface display screening

The yeast surface display screening was performed using the protocol as previously described. Briefly, DNAs encoding the binding protein sequences were transformed into EBY-100 yeast strains. The yeast cells were grown in CTUG medium and induced in SGCAA medium. After washing with FACS-buffer (PBS, Fisher Scientific, supplemented with 1% w/v bovine serum albumin, Sigma-Aldrich), the cells were incubated with 1 µM biotinylated or Fc-tagged target protein domain together with streptavidin–phycoerythrin (SAPE, ThermoFisher, 1:100) and anti-c-Myc fluorescein isothiocyanate (FITC, Miltenyi Biotech, 6.8:100) for 60 min. After washing twice with FACS buffer, the yeast cells were then resuspended in the buffer and screened via FACS. Only cells with PE and FITC double-positive signals were sorted for next-round screening. After another round of enrichment, the cells were titrated with 100 nM, 10 nM and 1 nM for biotinylated target protein domain at 60 min, washed, and further stained with both streptavidin–phycoerythrin (SAPE, ThermoFisher) and anti-c-Myc fluorescein isothiocyanate (FITC, Miltenyi Biotech) at 1:100 ratio for 30 min. After washing twice with FACS buffer, the yeast cells at different concentrations were sorted individually via FACS and regrown for 2 days. Next, the cells from each subpool were lysed and their sequences were determined by next-generation sequencing.

### Combinatorial library design to optimize sequences

The hits from the initial screening were further optimized by either experimental optimization protocol^13^ or a virtual optimization protocol described previously^37^. In the experimental optimization protocol, site-saturated mutations were generated and screened by yeast surface display to identify beneficial mutations. In the virtual optimization protocol, interface residues were re-sampled massively (5000 replicates) using ProteinMPNN^14^ with a higher temperature of 0.4. As the binding pattern stays mostly the same, the re-sampled designs were later assessed by delta ddG predicted by AlphaFold2 initial guess^38^. We then ordered Ultramer oligonucleotides (Integrated DNA Technologies) containing the degenerate codons for the beneficial mutations experimentally tested or predicted. The constructed libraries were transformed into *Saccharomyces cerevisiae* EBY100. The transformation efficiencies were around 10^7^.

### Binding protein expression, purification, and characterization

Synthetic genes encoding designed proteins were purchased from Genscript or as eBlocks (IDT) and cloned into customized expression vectors with a 6x HIS tag using Golden Gate cloning BsaI-HF (NEB R3733L) and T4 DNA ligase (NEB M0202M). Proteins were expressed using autoinducing TBII media (Mpbio) supplemented with 50×5052 and 20 mM MgSO_4_ in BL21 DE3 *E. coli* cells. Proteins were expressed under antibiotic selection at 25 °C overnight after initial growth for 6-8 h at 37 °C. Cells were harvested by centrifugation at 4000x g and resuspended in lysis buffer (20 mM Tris, 300 mM NaCl, 5 mM imidazole, pH 8.0) containing protease inhibitors (Thermo Scientific) and Bovine pancreas DNaseI (Sigma-Aldrich) before lysis by sonication.

Proteins were purified by Immobilized Metal Affinity Chromatography (IMAC). Cleared lysates were incubated with 0.1-0.2 mL nickel NTA beads (Qiagen) for 20-40 minutes before washing beads with 5-10 column volumes of lysis buffer, 5-10 column volumes of wash buffer (20 mM Tris, 300 mM NaCl, 30 mM imidazole, pH 8.0). Proteins were eluted with 1 mL of elution buffer (20 mM Tris, 300 mM NaCl, 300 mM imidazole, pH 8.0). All protein preparations were as a final step polished using size exclusion chromatography (SEC) on Superdex 75 Increase 10/300GL columns (Cytiva) using PBS buffer (Fisher Scientific). SDS-PAGE and LC/MS were used to verify peak fractions. Proteins were concentrated to concentrations between 0.5-10 mg/mL and stored at room temperature or flash frozen in liquid nitrogen for storage at -80 ℃. Thawing of flash-frozen aliquots was done at room temperature. All purification steps from IMAC were performed at ambient room temperature.

### Receptor ECD expression, purification, and characterization

The extracellular domains (ECDs) of human BMP type I receptors, ACVRL1 and BMPR1A, were expressed and purified using an oxidative folding and purification procedure identical to that previously reported for these ECDs^39^. To produce these ECDs with an avi-tag for site-specific biotinylation, the same overall procedure was used, but the pET plasmids used for expression were modified to include either a C-terminal or N-terminal avi-tag^40^, respectively. The ACVR1 ECD was produced similarly to BMPR1A using a pET32a construct (EMD-Millipore) without or with a C-terminal avi-tag, but with a slightly modified folding condition (2 mM reduced glutathione, 0.5 mM oxidized glutathione, 0.25 M L-Arg, 50 mM Tris-Cl, pH 8.0) and the protein was purified, without cleavage, on a SourceQ column (Cytiva Lifesciences) in 25 mM Tris-Cl, pH 8.2. Following purification, the ECD was separated away from the N-terminal thioredoxin and histidine tag by thrombin cleavage of the purified fusion protein, followed by collection of the flow through upon application to a HisPure Ni-NTA IMAC column (Thermo).

The ECDs of the type II receptors BMPR2, ACVR2A, and ACVR2B were produced with or without an avi-tag by transient transfection of plasmids encoding the ECDs into expi293 (Invitrogen) suspension adapted HEK293 cells. The plasmids used for this had the coding sequence for the human ECDs downstream of the rat serum albumin signal peptide, a histidine tag, an optional avi-tag, and the thrombin recognition site LVPRGS in the plasmid pcDNA3.1+ (Invitrogen). Expi293 suspension-adapted HEK293 cells (Invitrogen) were cultured in expi293 growth medium (Invitrogen) in baffled flasks with shaking (125 rpm) at 37° C with 8% CO_2_. For protein expression, the day before transfection cells were diluted to 2.5×10^6^ cells mL^-1^ and allowed to continue growing for 20 – 24 h. The transfection solution was prepared in 1/10th the volume of the total desired expression growth. For the transfection solution, CsCl-purified DNA (1.5 µg per mL total culture volume) was diluted with media to 1/20th the culture volume. Linear polyethylenimine MW 25000 (Polysciences) (4.5 µg per mL total volume) was diluted with media to 1/20th the culture volume. These two components were then combined and gently agitated. The transfection solution was allowed to incubate at room temperature for 30 min before being added to enough of the overnight cell culture to make 2.5×10^6^ cells mL^-1^ of the desired volume. Cells were grown in the presence of the transfection solution for 14-16 hrs before protein production was stimulated by the addition of 2.2 mM valproic acid (Alfa Aesar). Cells were allowed to continue to grow for 2.5 days and the conditioned media containing the desired protein was harvested. The BMPR2, ACVR2A, and ACVR2B ECDs were purified by binding the protein in the conditioned medium onto a HisPur Ni-NTA IMAC column (Thermo). The bound protein was eluted using a 0–0.5M imidazole gradient. The eluted protein peak was concentrated, deglycosylated with a 14 h incubation with PNGAse F at 30 °C, and digested with thrombin to remove the N-terminal histidine tag. The BMPR2 and ACVR2B ECDs were further purified by size exclusion chromatography using a Superdex 75 10/300 column (Cytiva Lifesciences), while the ACVR2A ECD was further purified on a Source Q high resolution ion exchange column in 25 mM Tricine, pH 8.0.

### Production of Fc-fused ACVRL1 agonists

For Fc-fused binding protein constructs, DNA fragments encoding the binding proteins were fused to the N-terminus of human or mouse IgG Fc domain with a C-terminal histidine tag and expressed in suspension-adapted expi293 cells as described above. Fc-fusion proteins were purified from the culture supernatants, in an endotoxin-free manner, by binding to a HisPure Ni-NTA IMAC column (Thermo). Fc-agonists were further purified by SEC on a Superdex 200 column (Cytiva Lifesciences). Endotoxin levels were assessed by a ToxinSensor LAL assay (Genscript) and found to be 1.1 EU mL^-1^ or lower.

### BirA catalyzed biotinylation of avi-tagged receptors

Biotinylation was performed using BirA biotin ligase as previously described^40^. Constructs were validated by measuring the intact mass using LC-ESI-TOF-MS where addition of a single biotin increases the protein mass by 226.3 Da. Following biotinylation, the proteins were repurified using SEC chromatography to remove the biotinylation reagents.

### NMR

^15^N-isotopically labeled ACVRL1-ECD and ACVR1-ECD proteins were prepared by growing bacterial cells in M9 minimal medium containing 0.1% (w/v) ^15^NH₄Cl. NMR samples were prepared in a 25 mM sodium phosphate buffer (pH 6.0) containing 5% D₂O and 0.02% (w/v) sodium azide, at receptor concentrations of 100 µM. NMR spectra were acquired at 32 °C. To assess receptor-binding specificity, ¹⁵N-labeled ACVRL1-ECD or ACVR1-ECD was analyzed in the absence and presence of the unlabeled designed binding proteins, ACVRL1_bp or ACVR1_bp. Each binding protein was added at a binding protein-to-receptor molar ratio of 1.2:1. NMR spectra were compared to assess binding-induced chemical shift perturbations for cognate and non-cognate receptor–binding protein pairs.

### Crystallization, data collection, and structure determination

Complexes of the ACVR2A extracellular domain with the designed binding proteins were isolated by SEC and crystallized by sitting-drop vapor diffusion in 96-well plates (50 µL well solution) at 16 °C, with drops set by a Mosquito crystallization robot (SPT Labtech) mixing 100 nL of protein complex with 100 nL of well solution. The ACVR2A:ACVR2A_bp2 (27.1 mg/mL) crystallized in 0.2 M sodium formate, 0.1 M Bis-Tris propane pH 8.5, 20% w/v PEG 3350, and was cryoprotected with 27.5% glycerol. The ACVR2A:ACVR2A_bp1 complex (43.44 mg/mL) crystallized in Morpheus Fusion solution (C9: 2 mM oxometalates, 0.12 M monosaccharide mix 1, 0.1 M Buffer System 1 pH 6.5, 30% Precipitant Mix 3) and was cryoprotected with 10% 1,6-hexanediol. Crystals were mounted in nylon loops, excess solution was wicked away, and crystals were flash-cooled in liquid nitrogen.

Diffraction data were collected at the Stanford Synchrotron Radiation Lightsource (SSRL, beamline BL12-2). Images were integrated with iMOSFLM^41^; space groups were confirmed with POINTLESS^42,43^; and data were scaled and reduced with AIMLESS^44^, ctruncate^45^ and the CCP4 suite^46^. Structures were solved by molecular replacement in Phaser^47^ using the design models as search models, followed by iterative refinement in phenix.refine^48^ and manual building in Coot^49^; geometry was validated with MolProbity^50^. Data-collection and refinement statistics are given in Supplementary Table 1. Structures were deposited in the Protein Data Bank (39NT, 39NU).

### Bio-layer interferometry (BLI)

The BLI experiments were performed on an OctetRED96 BLI system (ForteBio) at 25 °C in HBS-EP buffer (Cytiva Life Sciences) supplemented with 0.2 % w/v bovine serum albumin (BSA, SigmaAldrich). Prior to measurements, streptavidin- or protein A coated biosensors were first equilibrated for at least 10 min in the assay buffer. Biotinylated or Fc-tagged target proteins were immobilized onto the biosensors by dipping them into a solution with 100 nM protein until the loading signal reaches 0.5 - 1 nm. Association and dissociation of the analytes were monitored by dipping biosensors in the solutions containing analytes at various concentrations for 300 s followed by dipping the biosensors in fresh buffer for 300 s. Experiments were performed at 25 °C while rotating at 1000 rpm. Global kinetic or steady-state fits were performed on buffer-subtracted data using the manufacturer’s software (Data Analysis 12.1) assuming a 1:1 binding model.

Biotinylated receptors were loaded on streptavidin-coated tips (Sartorius cat. No 18-5019) at 50 nM. Receptor-loaded tips were tested against various binding proteins at 100 and 10 nM to determine binding specificity to each BMP receptor. BMP9 was tested at 20 nM. BMP2 and BMP7 were tested at 200 nM.

### Cell Culture

EA-BRE reporter cells were generated by the group of Peter ten Dijke. Lentiviral particles were produced using HEK293T cells, and EA.hy926 cells were subsequently transduced to generate stable BRE-mCherry-D2 expressing cells, referred to as EA-BRE. A monoclonal line was selected by limiting dilution to increase the uniformity in response signal upon activation. Cells were cultured in high-glucose DMEM (Gibco, cat. 11-965-092) supplemented with 10% fetal bovine serum (Cytiva) and 1X antibiotic (final concentrations: 100 U/mL penicillin, 100 µg/mL streptomycin). Cells were passaged at 70-80% confluence using 0.05% trypsin-EDTA (Gibco, 25300054), neutralized with serum-containing medium, and split 1:5-1:10 every 2-3 days. Cells were used at passage < 20 and tested negative for mycoplasma based on RNA-seq sequencing from Plasmidsaurus.

Pooled primary human umbilical vein endothelial cells (HUVEC; PromoCell, C-12208, lot 477Z015) were cultured in Endothelial Cell Growth Medium 2 (EGM2, containing 2% fetal bovine serum (FBS) and growth factors; PromoCell, C-22111) at 37 °C in a humidified atmosphere of 5% CO₂. Cells were passaged at 80-90% confluence using 0.05% trypsin-EDTA (Gibco, 25300054), neutralized with serum-containing medium, and split 1:3 every 2-3 days. Medium was replaced every 2 days. Cells were used at passage ≤ 6 from receipt and were certified as negative for mycoplasma by PromoCell.

C2C12 mouse myoblasts (ATCC) were cultured in high-glucose Dulbecco’s Modified Eagle’s Medium (DMEM, Sigma, D5796) supplemented with 10% fetal bovine serum (FBS; Gibco, A5669401) and 1X antibiotic/antimycotic (final concentrations: 100 U/mL penicillin, 100 µg/mL streptomycin, and 0.25 µg/mL amphotericin B; Cytiva, SV3007901) at 37 °C in a humidified atmosphere of 5% CO₂. Cells were passaged at 70-80% confluence using 0.05% trypsin-EDTA (Gibco, 25300054), neutralized with serum-containing medium, and split 1:5-1:10 every 2-3 days. Cells were used at passage ≤ 16 and tested negative for mycoplasma using PCR (SouthernBiotech, 13100-01).

Human bone marrow derived mesenchymal stem cells (MSCs, ATCC) and primary human osteoblasts (OBs, Sigma-Aldrich) were maintained in Advanced DMEM (ThermoFisher Scientific) supplemented with 10% FBS, 2 mM L-glutamine, 50 U/mL penicillin, and 50 µg/mL streptomycin (all purchased from ThermoFisher Scientific) at 37 °C in a humidified atmosphere of 5% CO₂. Cells were passaged at 70-80% confluence using TrypLE (Gibco), neutralized with serum-containing medium, and split 1:3 every 6-7 days. Cells were used at passage ≤ 5 and tested negative for mycoplasma using the MycoAlert Mycoplasma Detection kit (Lonza).

Human foreskin fibroblasts (FFs) were cultured in standard DMEM (ThermoFisher Scientific) supplemented with 10% FBS, 2 mM L-glutamine, 50 U/mL penicillin, and 50 µg/mL streptomycin (all purchased from ThermoFisher Scientific) at 37 °C in a humidified atmosphere of 5% CO₂. Cells were passaged at 70-80% confluence using TrypLE (Gibco), neutralized with serum-containing medium, and split 1:4 every 4-5 days. Cells were used at passage ≤ 10 and tested negative for mycoplasma using the MycoAlert Mycoplasma Detection kit (Lonza).

EA.hy926, HeLa, and A549 cell lines were cultured in high-glucose DMEM (Gibco, cat. 11-965-092) supplemented with 10% FBS (Cytiva), and 1X antibiotic/antimycotic (final concentrations: 100 U/mL penicillin, 100 µg/mL streptomycin). Cells were passaged at 70-80% confluence using 0.05% trypsin-EDTA (Gibco, 25300054), neutralized with serum-containing medium, and split 1:5-1:10 every 2-3 days. Cells were used at passage < 20 and tested negative for mycoplasma based on mycoplasma sequence detection from RNA-seq sequencing data from Plasmidsaurus.

### Bulk RNA-sequencing

Cells were seeded overnight at 3×10^5^ cells/well in a 12 well flat-bottom tissue culture plate in aforementioned media conditions per cell type in triplicate for each condition. Cells were then starved in starvation medium (respective media without FBS) overnight. BMP9 (0.517 nM), linear ACVRL1-ACVR2A (1 nM), or vehicle (PBS) in starvation media was added to cells and incubated for 4 hours prior to aspiration of media and lysis with 150 µl RNA/DNA shield (Zymo cat. #R1100-50). Samples were submitted for bulk-RNA-sequencing through Plasmidsaurus.

FASTQ files were downloaded from Plasmidsaurus for further analysis. UMIs were collapsed with an allowed hamming distance of one. After deduplication, libraries were pseudoaligned with kallisto v0.52.0 (single-end mode, fragment length 200 nt, s.d. 20 nt) to indices built from GRCh38 and GRCm39 for human and mouse transcriptomes respectively. Estimated counts were summed to gene level using a transcript-to-gene map from the Ensembl. Libraries were 3’ libraries and expression is reported as counts per million (CPM). Differential expression was analyzed with edgeR 3.38.4 and limma 3.52.4. For each cell type, genes were filtered by expression, normalized by trimmed mean of M-values (TMM), and counts were transformed with voom. Differentially expressed genes were defined as FDR <0.05 and the absolute value of log2 fold change > 1. Raw and processed data has been deposited to GEO (accession code GSE355879).

### Fluorescence Reporter Assay

EA-BRE cells were seeded at 2.5e4 cells per well in 96-well plates and allowed to adhere overnight in complete medium (10% FBS, 1% pen-strep, DMEM high-glucose). Cells were then serum-starved overnight in serum-free media (1% pen-strep, DMEM high-glucose). Cells were then treated with vehicle (PBS), purified designed proteins, or native BMP ligands at various concentrations for 16 hours. For any heterodimer-based screening, LHD101A- or LHD101B-tagged proteins were mixed at equimolar ratios and incubated for 15 minutes prior to addition. For inhibition assays, cells were preincubated with designed BMP receptor binding proteins for 1 hour prior to stimulation with designed or native agonists. The mCherry fluorescence was quantified by flow cytometry (Attune NxT) and analyzed using FlowJo (version 10). EC50 and Emax values were fitted by fitting a 4 parameter logistic curve fit.

### Western Blot

HUVECs (passage ≤ 6) were seeded in 6-well plates at 15,625 cells/cm^2^ and grown for 2 days to ∼90% confluency. Cells were washed with phosphate buffered saline (PBS; Corning, 21-040-CV) and serum-starved for 4 h in 2 mL Endothelial Cell Basal Media 2 (EBM2, without growth factors; PromoCell, C-22211) supplemented with 0.2% FBS. Ligands were serially diluted in EBM2/0.2% FBS. Media was aspirated from cells and 1 mL of diluted ligand was added to each well for 45 minutes. BMP9 growth factor domain dimer (GFD) was included as a positive control and EBM2/0.2% FBS served as a negative control. C2C12 cells (passage ≤ 16) were seeded at 13,000 cells/cm^2^, grown for 2 days to ∼80% confluency, serum-starved for 4 h in 2 mL DMEM/0.2% FBS, and stimulated as described for HUVECs.

To collect cell lysates, cells were washed with cold PBS, lysed on ice with 100 µL RIPA Buffer (Thermo Scientific, 89900) with Halt™ Protease and Phosphatase Inhibitor Cocktail (Thermo Scientific, 78440), and stored at -80 °C. Thawed lysates were sonicated (2×10s, amplitude 10; Microson XL, Misonix), centrifuged at 18,500 x g for 10 min at 4 °C, and protein in the cleared supernatant was quantified by BCA assay (Thermo Scientific, 23227). Samples (10 µg) were reduced in 4x Protein Sample Loading Buffer (LI-COR, 928-40004) with 10% beta-mercaptoethanol, boiled at 95 °C for 5 minutes, resolved on hand-cast 10% Tris-Glycine SDS polyacrylamide gels, and transferred to nitrocellulose. Membranes were blocked for 1 h at room temp (RT) in Intercept (TBS) Blocking Buffer (LI-COR, 927-60001),incubated overnight at 4°C with rabbit anti-pSMAD1/5/9 (Cell Signaling Technology, 13820S; 1:1000) in TBS with 0.1% Tween-20 (TBST), then 1 h at RT with mouse anti-GAPDH (Abcam, ab8245; 1:10,000). Blots were washed (4×5 min; TBST), incubated for 1 h at RT with IRDye 800CW donkey anti-rabbit IgG (LI-COR, 926-32213) and IRDye 680LT goat anti-mouse (LI-COR, 926-68020) (both 1:12,000), washed again, and imaged on an Odyssey CLx system (LI-COR). Band intensities were measured in Image Studio (LI-COR, v5.2) and normalized to GAPDH. HUVEC dose-response data were averaged, plotted against log_10_ ligand concentration, and fit to four-parameter logistic model (variable slope) by nonlinear least squares in GraphPad Prism (v10). Data are presented as percent of maximum response, and EC_50_ values were derived from the fits. HUVEC data represent 3 individual dose points per ligand across two experiments. C2C12 data are presented as mean ± SD from three independent experiments with technical replicates averaged within each experiment (N = 3, 3 averaged replicates for agonists, 6 averaged replicates for the FBS control).

### Alkaline Phosphatase Activity Assay

C2C12 mouse myoblasts (passage ≤ 16) were seeded at 15,000 cells per well in 100 µL DMEM/10% FBS in 96-well tissue culture plates (Costar, 3595) and incubated overnight at 37°C, 5% CO₂. Cells were washed twice with serum-free DMEM and treated with ligands serially diluted in DMEM containing 2% FBS (100 µL/well) for 48 h. BMP9 GFD dimers were included as positive controls across a concentration series of 0.005 to 5 nM, with the lowest concentration corresponding to the pSMAD1/5/9 EC_50_ of BMP9 GFD dimer in HUVECs (∼0.005 nM). DMEM/2% FBS served as a negative control. After incubation, cells were washed twice with phosphate buffered saline (PBS; Corning, 21-040-CV), and 50 µL nuclease-free water was added per well. Plates were stored at -80 °C and subjected to three freeze-thaw cycles to lyse the cells. Lysates were incubated with 100 µL p-nitrophenyl phosphate liquid substrate (pNPP; Sigma, N7653) per well at 37 °C, protected from light, for 12 min. Incubation time was optimized to keep readings within the linear range of the plate reader. The reaction was stopped with 50 µL of 3 M NaOH, and absorbance was measured immediately at 405 nm on a BioTek Synergy H1 microplate reader. Alkaline phosphatase (ALP) activity is reported as background-subtracted absorbance (AU) of the p-nitrophenol product, without normalization to cell number or total protein. Averaged absorbance values were plotted against agonist concentration in GraphPad Prism (v10). Data represent N = 3 individual experiments, in duplicate.

### Animals and whole-mount Immunofluorescence

All animal procedures were reviewed and approved by the Institutional Animal Care and Use Committee (IACUC) of Barrow Neurological Institute/St. Joseph’s Hospital and Medical Center (Protocol 650). The therapeutic potential of the mFc-ACVRL1-ACVR2A agonist was evaluated using an inducible endothelial cell-specific *Eng* knockout mouse model (*Cdh5-*CreER*; Eng*^fl/fl^; hereafter referred to as *Eng*-iECKO)^32–35^. All mutant mice used in this study were maintained on a mixed (129Sv/C57BL6) genetic background. Neonatal *Eng*-iECKO mice and control littermates received intragastric injection of tamoxifen (100 μg per pup) once daily for four consecutive days from postnatal day 1 (P1–P4). The mFc-ACVRL1-ACVR2A agonist (2 mg/kg body weight) or saline was administered intraperitoneally once daily from P1 to P6. Eyes were enucleated from P7 neonates and fixed in 4% paraformaldehyde, followed by retinal dissection for whole-mount immunofluorescence analysis.

For retinal vascular staining, anti-CD31 (Biocare medical, CM303B; 1:200) and anti-SMA-Cy3 (Sigma, C6198;1:200) were used as primary antibodies. CD31 staining was detected using an Alexa Fluor 488-conjugated donkey anti-rat IgG secondary antibody (Thermo Scientific, A21208). Fluorescence images were acquired using a BZ-X700 microscope (Keyence). The number of AVMs was quantified in retinas from control mice (n = 16), saline-treated *Eng-*iECKO mice (n = 26), and mFc-ACVRL1-ACVR2A agonist-treated *Eng-*iECKO mice (n = 10). AVM counts were compared by Kruskal-Wallis tested followed by Dunn’s multiple-comparisons test with Bonferroni correction. A P value < 0.05 was considered statistically significant.

### Analyses of human-atlas scRNA-seq datasets

Single cell RNA-sequencing data for human cell types^18^ were downloaded as annotated objects from cellxgene (https://cellxgene.cziscience.com/datasets). The H5ad was loaded through scanpy for data processing and visualization. First, data was subset for a single assay type to minimize chemistry-based differences (10x3’v3). Then, cell types less than or equal to 200 cells were filtered for more accurate pseudobulk analyses. To determine receptor expression levels, raw count matrices were aggregated per gene. Gene counts were divided by the total number of reads and normalized to a scaling factor of one million for counts per million (CPM) normalization. Ensembl IDs of desired BMP receptors were utilized to determine CPM values for each BMP receptor. These values were used to generate cell-type ranked bar charts of BMP receptor expression. In addition, products of BMP receptor expression (CPM value of type I receptor multiplied by the CPM value of a type II receptor) were determined for each cell type to identify which cell types expressed receptor combinations most specifically. Endothelial co-expression was compared with all other cell types by two-sided Mann-Whitney U test (rank-biserial r), and with each compartment by Dunn’s test with Benjamini-Hochberg correction following a Kruskal-Wallis test.

## REFERENCES

1. Mueller, T. D. & Nickel, J. Promiscuity and specificity in BMP receptor activation. FEBS Lett. 586, 1846–1859 (2012).

2. Ross, S. et al. Smads orchestrate specific histone modifications and chromatin remodeling to activate transcription. EMBO J. 25, 4490–4502 (2006).

3. Martin-Malpartida, P. et al. Structural basis for genome wide recognition of 5-bp GC motifs by SMAD transcription factors. Nat. Commun. 8, 2070 (2017).

4. Gaarenstroom, T. & Hill, C. S. TGF-β signaling to chromatin: How Smads regulate transcription during self-renewal and differentiation. Semin. Cell Dev. Biol. 32, 107–118 (2014).

5. Sreekumar, V. et al. BMP9 a possible alternative drug for the recently withdrawn BMP7? New perspectives for (re-)implementation by personalized medicine. Arch. Toxicol. 91, 1353–1366 (2017).

6. Long, L. et al. Selective enhancement of endothelial BMPR-II with BMP9 reverses pulmonary arterial hypertension. Nat. Med. 21, 777–785 (2015).

7. McKay, W. F., Peckham, S. M. & Badura, J. M. A comprehensive clinical review of recombinant human bone morphogenetic protein-2 (INFUSE® Bone Graft). Int. Orthop. 31, 729–734 (2007).

8. Scheufler, C., Sebald, W. & Hülsmeyer, M. Crystal structure of human bone morphogenetic protein-2 at 2.7 Å resolution1. J. Mol. Biol. 287, 103–115 (1999).

9. Lo, K. W.-H., Ulery, B. D., Ashe, K. M. & Laurencin, C. T. Studies of Bone Morphogenetic Protein based Surgical Repair. Adv. Drug Deliv. Rev. 64, 1277–1291 (2012).

10. Jeong, C. H. et al. Micellized protein transduction domain-bone morphogenetic protein-2 accelerates bone healing in a rat tibial distraction osteogenesis model. Acta Biomater. 170, 360–375 (2023).

11. Qutaina, S. et al. ALK1-BMPRII agonism by clustering bispecific antibodies treats hereditary hemorrhagic telangiectasia. Preprint at 10.1101/2025.08.13.670104 (2025).

12. Sappington, I. et al. Improved protein binder design using beta-pairing targeted RFdiffusion. 2024.10.11.617496 Preprint at 10.1101/2024.10.11.617496 (2024).

13. Cao, L. et al. Design of protein-binding proteins from the target structure alone. Nature 605, 551–560 (2022).

14. Dauparas, J. et al. Robust deep learning–based protein sequence design using ProteinMPNN. Science 378, 49–56 (2022).

15. Goumans, M.-J. et al. Activin Receptor-like Kinase (ALK)1 Is an Antagonistic Mediator of Lateral TGFβ/ALK5 Signaling. Mol. Cell 12, 817–828 (2003).

16. Roelen, B. A. J., van Rooijen, M. A. & Mummery, C. L. Expression of ALK-1, a type 1 serine/threonine kinase receptor, coincides with sites of vasculogenesis and angiogenesis in early mouse development. Dev. Dyn. 209, 418–430 (1997).

17. Seki, T., Yun, J. & Oh, S. P. Arterial endothelium-specific activin receptor-like kinase 1 expression suggests its role in arterialization and vascular remodeling. Circ. Res. 93, 682–689 (2003).

18. THE TABULA SAPIENS CONSORTIUM. The Tabula Sapiens: A multiple-organ, single-cell transcriptomic atlas of humans. Science 376, eabl4896 (2022).

19. Ma, J. et al. Inhibiting Endothelial Cell Function in Normal and Tumor Angiogenesis Using BMP Type I Receptor Macrocyclic Kinase Inhibitors. Cancers 13, 2951 (2021).

20. Sahtoe, D. D. et al. Reconfigurable asymmetric protein assemblies through implicit negative design. Science 375, eabj7662 (2022).

21. Schwartze, T. A. et al. Molecular Basis of Interchain Disulfide Bond Formation in BMP-9 and BMP-10. J. Mol. Biol. 437, 168935 (2025).

22. Knaus, P. & Sebald, W. Cooperativity of binding epitopes and receptor chains in the BMP/TGFbeta superfamily. Biol. Chem. 382, 1189–1195 (2001).

23. Isaacs, M. J. et al. Bone Morphogenetic Protein-2 and -6 Heterodimer Illustrates the Nature of Ligand-Receptor Assembly. Mol. Endocrinol. 24, 1469–1477 (2010).

24. Moraga, I. et al. Tuning cytokine receptor signaling by re-orienting dimer geometry with surrogate ligands. Cell 160, 1196–1208 (2015).

25. Expòsit, M. et al. Geometric Tuning of Cytokine Receptor Association Modulates Synthetic Agonist Signaling. Preprint at 10.1101/2025.10.12.681819 (2025).

26. Salmon, R. M. et al. Molecular basis of ALK1-mediated signalling by BMP9/BMP10 and their prodomain-bound forms. Nat. Commun. 11, 1621 (2020).

27. Katagiri, T. et al. Bone morphogenetic protein-2 converts the differentiation pathway of C2C12 myoblasts into the osteoblast lineage. J. Cell Biol. 127, 1755–1766 (1994).

28. Lamplot, J. D. et al. BMP9 signaling in stem cell differentiation and osteogenesis. Am. J. Stem Cells 2, 1–21 (2013).

29. Roman, B. L. & Hinck, A. P. ALK1 signaling in development and disease: new paradigms. Cell. Mol. Life Sci. CMLS 74, 4539–4560 (2017).

30. Ruiz-Llorente, L. et al. Endoglin and alk1 as therapeutic targets for hereditary hemorrhagic telangiectasia. Expert Opin. Ther. Targets 21, 933–947 (2017).

31. Xu, B. et al. Vascular Endothelial Growth Factor Induces Abnormal Microvasculature in the Endoglin Heterozygous Mouse Brain. J. Cereb. Blood Flow Metab. 24, 237–244 (2004).

32. Bourdeau, A., Dumont, D. J. & Letarte, M. A murine model of hereditary hemorrhagic telangiectasia. J. Clin. Invest. 104, 1343–1351 (1999).

33. Tual-Chalot, S., Oh, P. & Arthur, H. M. Mouse Models of Hereditary Haemorrhagic Telangiectasia: Recent Advances and Future Challenges. Front. Genet. 6, (2015).

34. Sorensen, L. K., Brooke, B. S., Li, D. Y. & Urness, L. D. Loss of distinct arterial and venous boundaries in mice lacking endoglin, a vascular-specific TGFbeta coreceptor. Dev. Biol. 261, 235–250 (2003).

35. Allinson, K. R., Carvalho, R. L. C., van den Brink, S., Mummery, C. L. & Arthur, H. M. Generation of a floxed allele of the mouse endoglin gene. genesis 45, 391–395 (2007).

36. Watson, J. L. et al. De novo design of protein structure and function with RFdiffusion. Nature 620, 1089–1100 (2023).

37. Yang, W. et al. Design of high-affinity binders to immune modulating receptors for cancer immunotherapy. Nat. Commun. 16, 2001 (2025).

38. Bennett, N. R. et al. Improving de novo protein binder design with deep learning. Nat. Commun. 14, 2625 (2023).

39. Mahlawat, P., Ilangovan, U., Biswas, T., Sun, L.-Z. & Hinck, A. P. Structure of the Alk1 Extracellular Domain and Characterization of Its Bone Morphogenetic Protein (BMP) Binding Properties. Biochemistry 51, 6328–6341 (2012).

40. Cull, M. G. & Schatz, P. J. Biotinylation of proteins in vivo and in vitro using small peptide tags. Methods Enzymol. 326, 430–440 (2000).

41. Battye, T. G. G., Kontogiannis, L., Johnson, O., Powell, H. R. & Leslie, A. G. W. iMOSFLM: a new graphical interface for diffraction-image processing with MOSFLM. Acta Crystallogr. D Biol. Crystallogr. 67, 271–281 (2011).

42. Evans, P. R. An introduction to data reduction: space-group determination, scaling and intensity statistics. Acta Crystallogr. D Biol. Crystallogr. 67, 282–292 (2011).

43. Evans, P. Scaling and assessment of data quality. Acta Crystallogr. D Biol. Crystallogr. 62, 72–82 (2006).

44. Evans, P. R. & Murshudov, G. N. How good are my data and what is the resolution? Acta Crystallogr. D Biol. Crystallogr. 69, 1204–1214 (2013).

45. French, S. & Wilson, K. On the treatment of negative intensity observations. Acta Crystallogr. A 34, 517–525 (1978).

46. Agirre, J. et al. The CCP4 suite: integrative software for macromolecular crystallography. Acta Crystallogr. Sect. Struct. Biol. 79, 449–461 (2023).

47. McCoy, A. J. et al. Phaser crystallographic software. J. Appl. Crystallogr. 40, 658–674 (2007).

48. Afonine, P. V. et al. Towards automated crystallographic structure refinement with phenix.refine. Acta Crystallogr. D Biol. Crystallogr. 68, 352–367 (2012).

49. Emsley, P., Lohkamp, B., Scott, W. G. & Cowtan, K. Features and development of Coot. Acta Crystallogr. D Biol. Crystallogr. 66, 486–501 (2010).

50. Williams, C. J. et al. MolProbity: More and better reference data for improved all-atom structure validation. Protein Sci. Publ. Protein Soc. 27, 293–315 (2018).

