## Supplemental Information for "Programmable control of BMP signaling with *de novo* receptor-specific modules"

[1]Department of Biochemistry, University of Washington, Seattle, WA, USA;
[2]Institute for Protein Design, University of Washington, Seattle, WA, USA;
[3]Department of Genome Sciences, University of Washington, Seattle, WA, USA;
[4]Department of Pharmaceutical and Biomedical Sciences, Northeastern University, Boston, MA, USA;
[5]Center for Drug Discovery, Northeastern University, Boston, MA, USA;
[6]Biomaterials, Biomechanics and Tissue Engineering Group, Department of Materials Science and Engineering, Universitat Politècnica de Catalunya – BarcelonaTech, Barcelona, Spain;
[7]Networking Research Centre of Bioengineering, Biomaterials and Nanomedicine, Institute of Health Carlos III, Madrid, Spain;
[8]Department of Structural Biology, University of Pittsburgh, Pittsburgh, PA, USA;
[9]Department of Human Genetics, University of Pittsburgh, Pittsburgh, PA, USA;
[10]Department of Translational Neuroscience, Barrow Neurological Institute, Phoenix, AZ, USA;
[11]Pittsburgh Heart, Lung, Blood, and Vascular Medicine Institute, University of Pittsburgh, Pittsburgh, PA, USA;
[12]Howard Hughes Medical Institute, University of Washington, Seattle, WA, USA
[†] These authors contributed equally
* Corresponding author

### Table of Contents


**Supplementary Figure 1.** Structural and sequence alignments of BMP receptors.

**Supplementary Figure 2.** Size-exclusion chromatography profiles and sequences of designed BMP receptor-binding proteins.

**Supplementary Figure 3.** Structural models of designed BMP receptor-binding proteins and comparison of receptor extracellular domains.

**Supplementary Figure 4.** Structural comparison of native BMP2 and designed binding proteins in complex with ACVR2A.

**Supplementary Figure 5.** Representative Western blots of HUVECs treated with BMP9 or the ACVRL1–ACVR2A agonist.

**Supplementary Figure 6.** RNA-seq analysis of C2C12 cells treated with BMP9 or the ACVRL1–ACVR2A agonist.

**Supplementary Table 1.** X-ray diffraction data collection and refinement statistics for ACVR2A_bp1 and ACVR2A_bp2 in complex with ACVR2A.

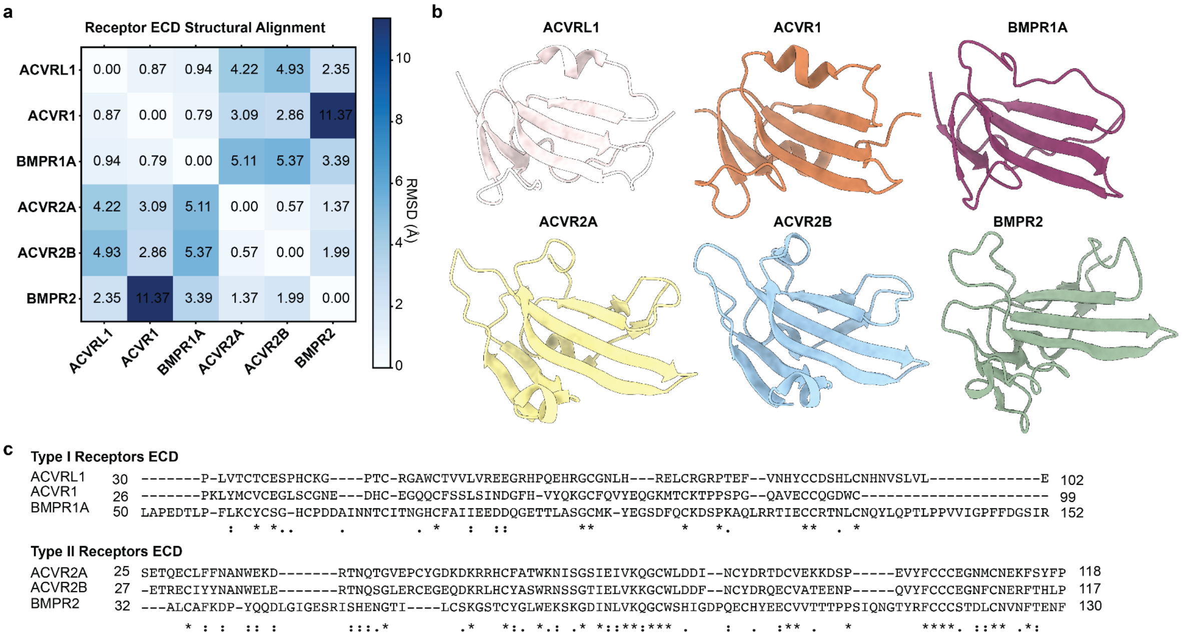


**Supplementary Figure 1. Structural and sequence alignment of BMP receptors**
(a) Receptor extracellular domain alignment across BMP receptors. BMP receptor extracellular domains were aligned in PyMOL and backbone RMSD was measured across all pairs to determine structural similarity across receptors. (b) Structures of BMP receptor ECDS, superaligned. (c) Individual sequence alignments for the ECDs of type I and type II BMP receptors.

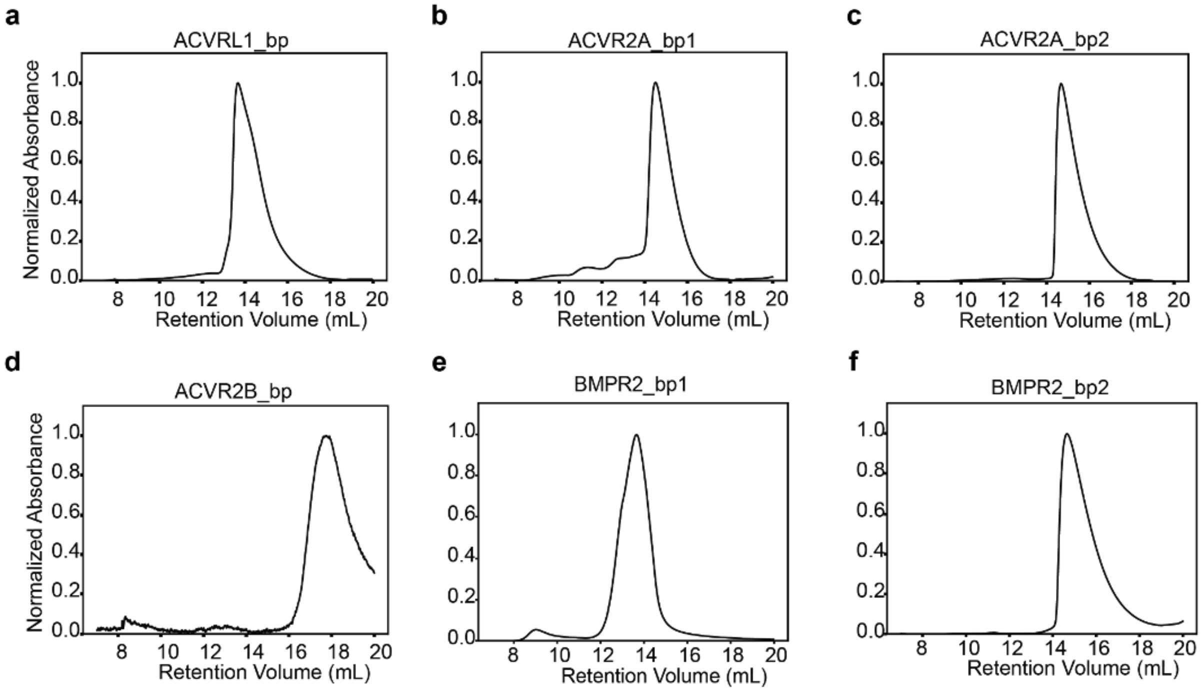


**g**

| Design Name | Sequences |
| --- | --- |
| **ACVRL1_bp1** | GQEEIFRALALFSADLLNIEDVKIESKDGRVKVTVKGNSPDSEEFERYLRELAERLGLEVEIERT |
| **ACVR2A_bp1** | PEKEVAELFHKAREAFQKRDIEKLKEIEKKIEELYKETGQPAVRHPLELVKFFIEELE |
| **ACVR2A_bp2** | TEHVARFTALAALEMAKYRRDPEDMRHFLELAERAAHEANDPELEEEVERVKEEL |
| **ACVR2B_bp1** | NRWRATARFAMRMAKIFIERGNKERARHFLDQAMRIAELQGDEELLKEVRELLEELE |
| **BMPR2_bp1** | NLEALIFFNRVQARFLGSERYLEVANQAEEALRRGDREKAYQILLESEKSL |
| **BMPR2_bp2** | TEEEKVKKLIEKIREAAKRGDRHLRYRLLHELERIAVKLGDWRILVQLVEAAKEAEEIN |

**Supplementary Figure 2. SEC traces and sequences of BMP receptor binding proteins**
(a-f) SEC traces of individual binding proteins. (g) Designed BMP receptor protein binder sequences

**1.**

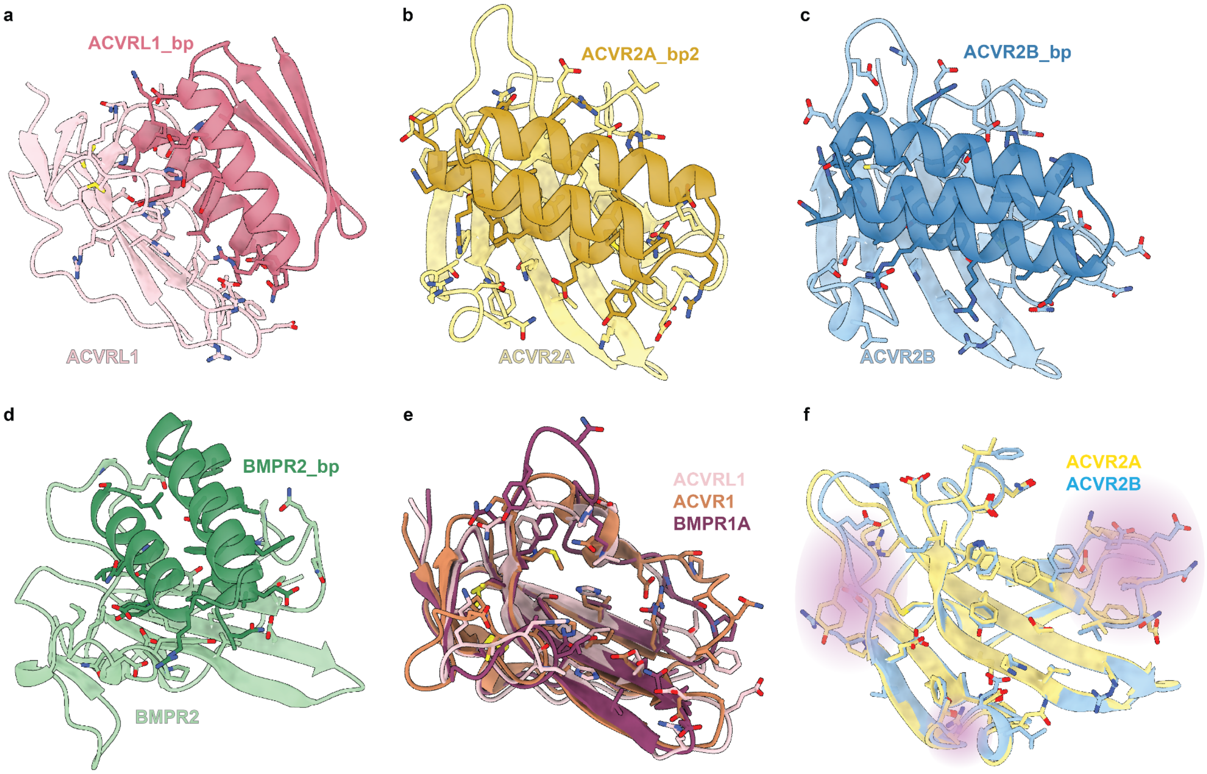


**Supplementary Figure 3. Structural models of designed BMP receptor binding proteins and comparison of receptor extracellular domains.** (a–d) Predicted complexes of designed binding proteins with ACVRL1 (a), ACVR2A (b), ACVR2B (c), and BMPR2 (d). Receptors are shown in lighter shades and their corresponding binding proteins in darker shades. **(e)** Structural superposition of type I receptor ECDs (ACVRL1, ACVR1, and BMPR1A), highlighting sequence divergence at the ACVRL1_bp-binding interface. **(f)** Structural superposition of type II receptor ECDs (ACVR2A and ACVR2B), showing highly similar binding surfaces with differences in charged residues at the interface (highlighted).

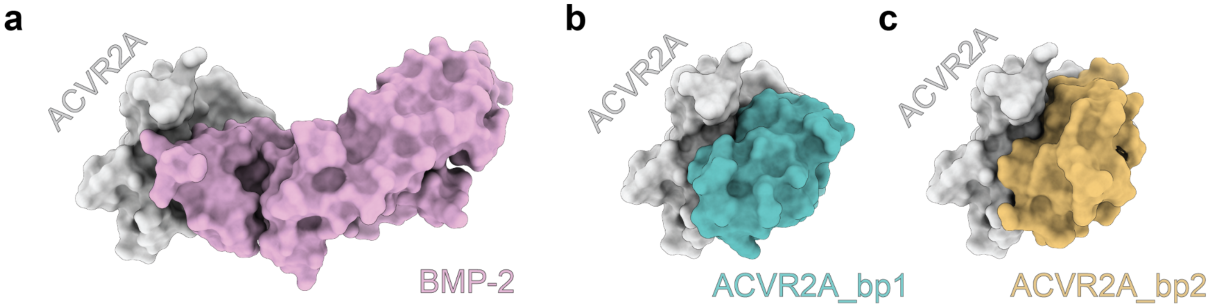


**Supplementary Figure 4. Structural comparison of native BMP-2 binding ACVR2A and ACVR2A binding proteins.** (a) Structure of BMP-2 in complex with ACVR2A_ECD (PDB ID: 2GOO). (b) Globular structure of ACVR2A_bp1 in complex with ACVR2A_ECD. (c) Globular structure of ACVR2A_bp2 with ACVR2A_ECD.

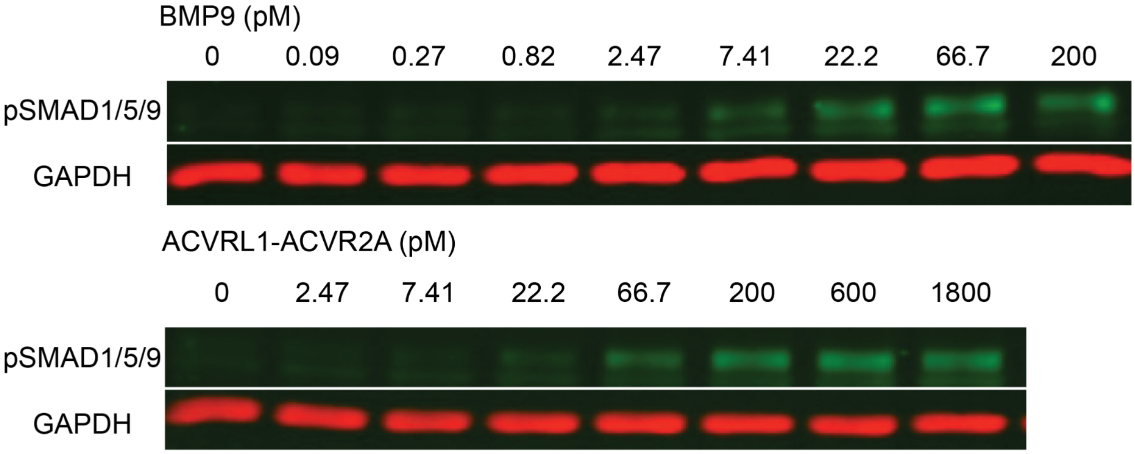


**Supplementary Figure 5.** Representative Western blots of HUVECs treated with BMP9 or the ACVRL1–ACVR2A agonist. Phosphorylated SMAD1/5/9 (green) and GAPDH (red) levels in HUVECs treated with increasing concentrations of BMP9 (top) or the ACVRL1–ACVR2A agonist (bottom). Quantification of SMAD1/5/9 phosphorylation is shown in Fig. 5d.

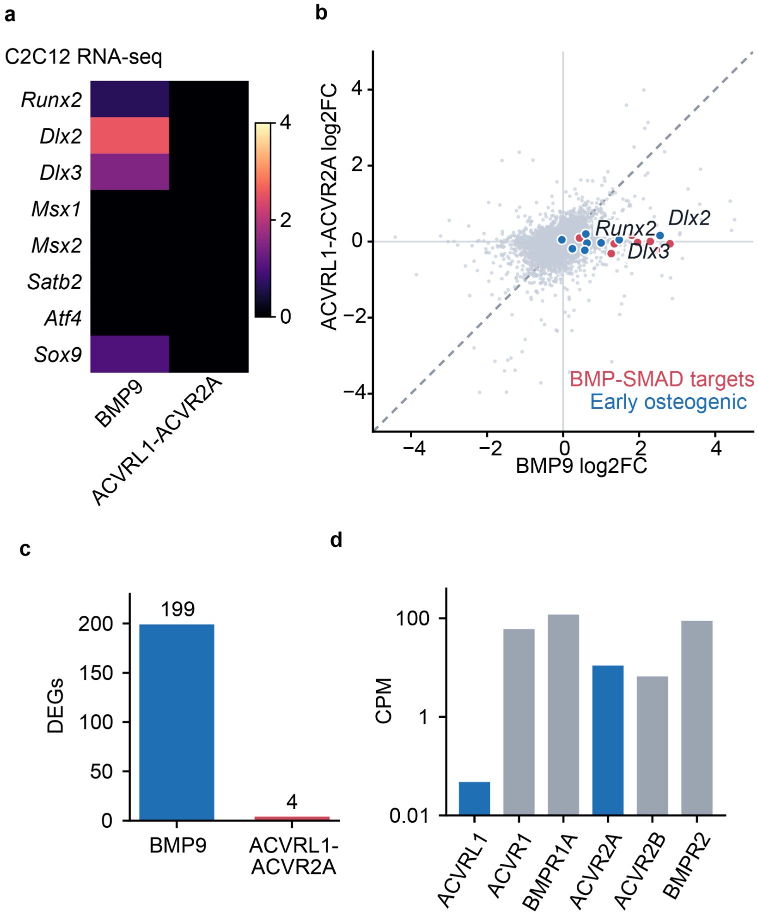



**Supplementary Figure 6. RNA-seq analysis of BMP9- and ACVRL1–ACVR2A-treated C2C12 cells.** (a) Heatmap showing $log_2$ fold changes ($log_2FC$) of BMP–SMAD target genes and early osteogenic markers following BMP9 or ACVRL1–ACVR2A treatment. (b) Comparison of gene expression changes induced by BMP9 and ACVRL1–ACVR2A. Each point represents a gene, with BMP–SMAD targets highlighted in red and early osteogenic markers in blue. (c) Number of differentially expressed genes (DEGs) following BMP9 or ACVRL1–ACVR2A treatment compared to unstimulated C2C12 cells. (d) RNA-seq expression levels of BMP receptor genes in C2C12 cells, expressed as counts per million (CPM).

| | **ACVR2A_bp1** | **ACVR2A_bp2** |
| --- | --- | --- |
| PDB ID | 39NT | 39NU |
| **Data collection** | | |
| X-ray source | SSRL beamline BL12-2 | SSRL beamline BL12-2 |
| Wavelength (Å) | 0.98 | 0.98 |
| Detector | DECTRIS EIGER2 XE 16M | DECTRIS EIGER2 XE 16M |
| **Data reduction** | | |
| Space group | $P\ 1\ 2_1\ 1$ (No. 4) | $P\ 1\ 2_1\ 1$ (No. 4) |
| a, b, c (Å) | 67.10, 107.45, 75.83 | 41.01, 55.58, 80.53 |
| α, β, γ (°) | 90.00, 115.59, 90.00 | 90.00, 97.49, 90.00 |
| Completeness (%) | 98.6 (99.0) | 90.7 (59.2) |
| Resolution (Å) | 42.25–2.25 (2.32–2.25) | 79.84–1.75 (1.85–1.75) |
| $R_{meas}$ | 0.090 (2.124) | 0.315 (3.464) |
| $R_{pim}$ | 0.034 (0.793) | 0.121 (1.607) |
| $\langle I/\sigma(I) \rangle$ | 11.6 (1.0) | 3.6 (1.2) |
| Redundancy / multiplicity | 7.0 (7.0) | 6.3 (4.3) |
| $CC_{1/2}$ | 0.999 (0.354) | 0.944 (0.564) |
| CC* | 1.0 (0.723) | 0.985 (0.849) |
| $\chi^2$ | 0.94 (0.91) | 0.78 (0.68) |
| Complexes per ASU | 4 | 2 |
| Solvent content (%) | 65.2 | 52.3 |
| Matthews coefficient ($Å^3$/Da) | 3.53 | 2.58 |
| Wilson B-factor ($Å^2$) | 56.6 | 26.09 |
| No. observations | 316,310 (29,278) | 206,248 (13,247) |
| No. reflections | 45,379 (4,187) | 32,838 (3,105) |
| **Refinement** | | |
| Resolution (Å) | 42.25–2.25 | 79.84–1.75 |
| $R_{work}$ / $R_{free}$ | 0.2088 / 0.2265 | 0.2075 / 0.2460 |
| R.m.s. deviations | | |
| Bond lengths (Å) | 0.01 | 0.01 |
| Bond angles (°) | 0.92 | 1.46 |
| **Model composition** | | |
| Residues | 615 | 312 |
| Atoms / non-hydrogen atoms | 5416 / 5416 | 2913 / 2913 |

| | **ACVR2A_bp1** | **ACVR2A_bp2** |
| --- | --- | --- |
| Protein (overall / heavy / backbone) | 5158 / 5158 / 2464 | 2587 / 2587 / 1252 |
| Ions and ligands (overall / heavy) | 0 / 0 | 38 / 38 |
| Waters | 258 | 288 |
| **B-factors ($Å^2$)** | | |
| Overall | 68.48 | 38.7 |
| Protein (overall / heavy / backbone) | 68.52 / 68.52 / 64.65 | 37.59 / 37.59 / 31.98 |
| Ions and ligands (overall / heavy) | 0 / 0 | 42.37 / 42.37 |
| Waters | 67.64 | 48.24 |
| **Validation** | | |
| Clashscore | 0 | 0.2 |
| MolProbity score | 0.5 | 0.58 |
| Ramachandran plot (%) | | |
| Allowed | 99.83 | 100 |
| Favored | 99.33 | 98.36 |
| Outliers | 0.17 | 0 |
| Rotamers (%) | | |
| Allowed | 100 | 100 |
| Favored | 100 | 98.21 |
| Outliers | 0 | 0 |
| Clashes | 0 | 1 |

**Supplemental Table 1. X-ray data collection and refinement statistics for ACVR2A_bp1 and ACVR2A_bp2.**
